# Natural and anthropogenic nutrient enrichment differentially impact coral resilience to thermal stress

**DOI:** 10.64898/2026.12.09.772719

**Authors:** Jessica G. Glazner, Claire M. Moreland-Ochoa, Zachary A. Quinlan, Christopher B. Wall, Justin T. Berg, Kim Falinski, Crawford Drury, Cali J. Falkenstein, Shannon KM. Cranston, Rayna McClintock, Andres M. Caraballo-Rodríguez, Craig E. Nelson, Megan J. Donahue

## Abstract

Terrestrial-derived nutrients alter coral physiology and reef function, yet experiments have largely focused on inorganic nutrients rather than the complex nutrient mixtures delivered by natural and anthropogenic sources. We tested the effects of chronic (80 days) enrichment from seabird guano and sewage effluent on two Hawaiian reef corals, *Montipora capitata* and *Porites compressa*, and assessed whether enrichment source influenced coral and Symbiodiniaceae responses to thermal stress and post-bleaching recovery relative to inorganic nutrient and ambient control treatments. Half of the corals remained at ambient temperatures throughout the experiment, while the other half were subjected to thermal bleaching and recovery under continuous nutrient dosing. Under ambient conditions, Guano and Effluent enriched photochemical efficiency in *P. compressa*, and Guano enriched total chlorophyll in *M. capitata*. During thermal stress, Guano-treated corals maintained higher photochemical efficiency in both species and exhibited faster post-stress recovery in *M. capitata*, whereas Effluent-treated *M. capitata* showed reduced recovery. Nutrient treatment did not affect recovery in *P. compressa*. Although thermal stress reduced growth, symbiont density, and chlorophyll, these responses were not influenced by nutrient enrichment. However, differences among nutrient sources affected photochemical performance and post-bleaching recovery, underscoring the importance of nutrient composition in shaping coral responses to environmental change.

## Introduction

Resource subsidies that cross ecosystem boundaries, such as dissolved organic and inorganic nutrients [1], can alter the ecological functioning of recipient systems [2–7]. The effects of allochthonous subsidies can have far-reaching consequences for ecosystem structure and biodiversity, reshaping trophic pathways and influencing the physiology, phenology, and distribution of organisms [8–11]. Global change is altering the composition and delivery of resource subsidies [7,8,12], including on coral reefs [13,14]. A key question is whether resource subsidies ameliorate or exacerbate organism and ecosystem responses to climate disturbances [12,15,16], which are increasing in frequency and severity [17].

Coral reefs are increasingly threatened by marine heatwaves that induce coral bleaching and mortality [18] via the breakdown of the symbiosis between the coral host and their dinoflagellate algae from the family Symbiodiniacea (hereafter, “symbionts”) [19]. The ability of reefs to recover from bleaching events is hypothesized to be influenced by local nutrient subsidies [20–22]. Recent work has demonstrated that subsidy composition can change the direction of a coral reef’s post-disturbance response, with certain nutrient regimes supporting recovery and others contributing to ecosystem decline [20,22,23]. Understanding how nutrient subsidies affect ecosystem resilience is therefore a priority for resource managers, but it remains unclear if resilience depends on differences in subsidy composition or differences in the ecological context of the recipient systems.

Anthropogenic land-based nutrient pollution has been linked to increased bleaching severity and a greater rate of decline in coral cover in response to thermal stress [22,24]. A primary anthropogenic nutrient subsidy into coastal waters is sewage effluent, which is composed of multiple chemical stressors for corals, including freshwater, dissolved inorganic and organic nutrients, solids, and other potentially toxic compounds and contaminants (e.g., pharmaceuticals, pesticides) [25]. Once discharged onto a coral reef, sewage effluent can decrease coral resilience to thermal stress [22,26], increase algal overgrowth [27], and elevate coral disease prevalence [28,29]. Reefs adjacent to dense human populations experience other pressures including overfishing, sedimentation, and coastal development [30], making it difficult to disentangle the direct effect of nutrient enrichment from other anthropogenic stressors.

In contrast to anthropogenic nutrients, remote reefs exposed to natural nutrient subsidies – such as guano from large seabird colonies [31] – have demonstrated greater productivity [32,33] and ecosystem recovery post-thermal stress [20]. Corals around seabird islands have also demonstrated higher growth rates [34,35] and higher autotrophic capacity [36,37] compared to equivalent reefs without seabird populations. However, the distinct chemical compositions of natural versus anthropogenic nutrient subsidies on corals have yet to be directly compared in experimental settings. Such tests would assist in reconciling divergent trajectories of coral responses to nutrient loading on remote versus populated islands.

Controlled nutrient-dosing experiments have utilized varying levels of inorganic nutrient enrichment (dissolved inorganic nitrogen (DIN) and phosphorus (DIP)) to resolve nutrient effects on coral physiology [38]. These works have collectively identified variable and often species-specific physiological responses of corals to inorganic nutrient enrichment [39,40] influenced by nitrogen species (ammonium versus nitrate) [21,41] and N:P stoichiometry [42–44]. These studies have found that exposure to low nutrient concentrations generally have a neutral or positive effect on holobiont growth and symbiont photophysiological variables (symbiont density, chlorophyll, photochemical efficiency), as well as the resilience of these metrics to thermal stress. However, under high nutrient enrichment – or imbalanced nutrient stoichiometry – coral performance declines, their symbiosis is disrupted, and sensitivity to thermal-stress increases [2,38,45]. Yet, these experiments don’t fully capture the range of compounds found within natural and anthropogenic nutrient sources, and inorganic nutrient dosing studies cannot capture the effects of complex organic enrichment subsidies. The overall objective of this experiment was to bridge this gap between field and tank studies on nutrient enrichment effects and interactions with resilience to thermal stress by directly comparing distinct complex nutrient enrichment sources in a controlled experimental setting. To accomplish this, we used a controlled nutrient-dosing experiment, exposing two reef-building corals (*Montipora capitata*, *Porites compressa*) to natural (seabird guano) and anthropogenic nutrient enrichment subsidies (primary treated sewage effluent) and inorganic nutrient regimes and subsequently heated half of the corals to measure thermal stress response and recovery. Here, we define “nutrient enrichment” as the mixture of dissolved inorganic nutrients, organic matter, and other compounds found within a specific source (e.g., sewage effluent or seabird guano), acknowledging that these nutrient sources are complex and not simply composed of dissolved inorganic nutrients. We quantified treatment and temperature effects on the coral host (net calcification) and algal symbionts (photochemical efficiency), and their symbiosis (total chlorophyll and symbiont densities). We hypothesized that while additional nutrient resources would support coral calcification and symbiont quantity and function relative to the control under ambient conditions, under thermal stress the corals exposed to natural nutrient enrichment (seabird guano) would exhibit greater thermal resilience and recovery than corals exposed to anthropogenic nutrient enrichment (wastewater effluent).

## Materials and Methods

### Study location and coral collection

This experiment occurred in an outdoor, flow-through seawater system at the Hawaiʻi Institute of Marine Biology (HIMB) in Kāne‘ohe Bay (O‘ahu, HI) from 5 May to 10 October 2023. The study examined *Montipora capitata* (Dana, 1846) and *Porites compressa* (Dana, 1846), the two most abundant reef building coral species in Kāneʻohe Bay [46]. Nine colonies per species were haphazardly selected from 1 meter depth on the eastern reef flat of Moku o Loʻe (21.43°N, 157.79°W). Collected colonies were greater than 10 meters apart to ensure genetic variation. Branches from the selected colonies were cut into 5-cm tall fragments using a wet bandsaw (Gryphon C-40 diamond band saw), attached to ceramic plugs with clear cyanoacrylate gel, placed into a 1300 L outdoor flow-through tank system, and left to acclimate for 5 weeks under 70% shade cloth and ambient seawater temperatures (23.5°C ± 1.2°C) prior to the start of the experiment.

### Experimental design

Treatment aquaria (6 L volume, polycarbonate) were placed in well-circulated flowing seawater baths (hereafter, “tank blocks”), with two tank blocks per species, one for each temperature treatment (n = 4 total tank blocks) (Figure 1a). Temperature treatments were applied to the entire tank block, whereas the nutrient treatments were dosed directly into each aquarium. Triplicate aquaria arranged haphazardly in each tank block were dosed with one of four nutrient enrichments: Effluent (E), Guano (G), Inorganic (I), and Control (C), at each of two temperatures: ambient and heated (+3 °C), for a total of 48 parallel aquaria: 12 aquaria - three aquaria per treatment - in each of the 4 tank blocks. Mounted *M. capitata* and *P. compressa* fragments were divided among the aquaria such that each parent colony (genet) was represented by three fragments (ramets) in each nutrient × temperature treatment (Figure 1a, 1b, Table S3). To minimize within-block variation in light and temperature, aquarium positions within tank blocks were haphazardly re-positioned each week. Experiments on *M. capitata* and *P. compressa* were run during the same period but in parallel systems to allow for a species-specific thermal stress duration.

**Figure 1.**
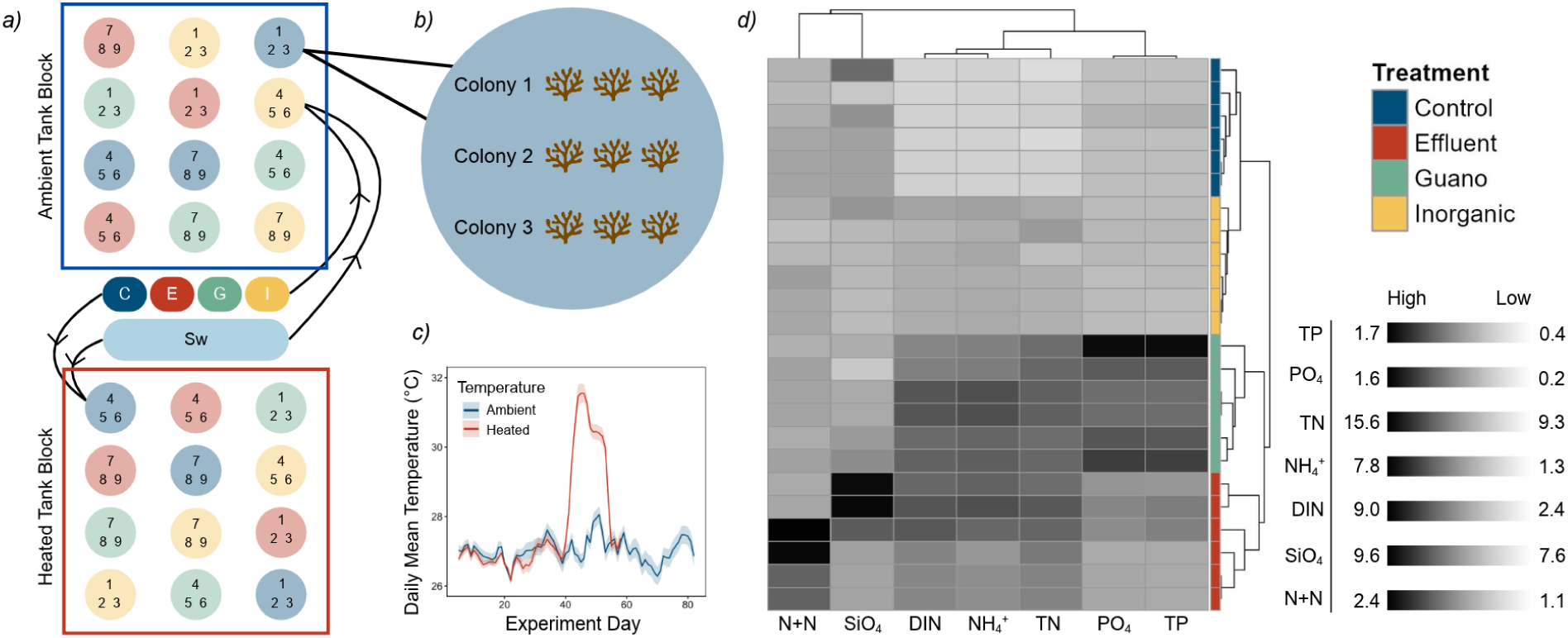
Experimental design and mean nutrient profiles of enrichment treatments. (**a**) The experimental set up for each species where seawater (Sw) and one of the four treatments (C, E, G, or I) were delivered through continuous peristalsis to the treatment aquaria within each tank block. The numbers inside each aquaria represent the nine colonies (genets) (**b**) each represented by three fragments (ramets) in each aquaria; (**c**) Mean daily temperatures and standard deviation among aquaria (*shaded area*) of the ambient and heated aquaria for *M. capitata* (see supplemental information for *P. compressa*), aquaria were condensed into one tank block for each species after the heat treatment (day 55) and returned to ambient temperature; (**d**) heatmap of nutrient concentrations (repeat samples of dosing containers as rows) shaded as standardized concentrations (scaled at right in µmol L^-1^) for total phosphorus (TP), phosphate (PO_4_^3-^), total nitrogen (TN), ammonia (NH_4_^+^), dissolved inorganic nitrogen (DIN), silicate (SiO_4_^2-^), and nitrite + nitrate (N+N).

### Nutrient enrichment source collection and dosing

We compared three sources of nutrient enrichment: seabird guano, sewage effluent, and laboratory grade inorganic nutrients. Dry seabird guano was collected in November 2022 from under Red-Footed Booby (*Sula sula*) nests and roosting sites at Palmyra Atoll in the central Pacific (5.89°N, 162.08°W), and immediately frozen to minimize additional volatilization. Guano was subsequently thawed, homogenized with deionized water in a commercial blender to form a slurry, then diluted (12.1 g slurry per 100 mL seawater), filtered (<40 μm), and frozen in 45 mL aliquots for use in the experiment. Primary treated sewage effluent was obtained from an O‘ahu sewage treatment facility; primary treatment removes solids, but maintains biological and chemical properties of untreated sewage, to ensure that the experimental treatment closely resembled effluent released by on-site sewage disposal systems (e.g., cesspools) into nearshore waters, a priority concern for the State of Hawaiʻi (State of Hawai‘i, 2018). Effluent was filtered through a 200 μm filter (A.O. Smith Sediment Filter) and UV sterilized (Viqua Sterilight S2Q-PV Silver Series UV System) to minimize biological exposure and meet all personnel health and safety requirements, then frozen in 530 mL aliquots and stored until use; effluent volume was increased to 591 mL on day 50 because of nitrification that had occurred during storage (Supplement Table S6, Figure 2b). To generate the inorganic nutrient treatment, stock solutions of laboratory grade reagent salts (64.9 mg of NH_4_Cl and 3.24 mg of KH_2_PO_4_) were added to 100 mL filtered, UV-sterilized seawater and frozen in 45 mL aliquots. Dissolved nutrient concentrations of each of the three stock solutions were analyzed in advance of the experiment to calculate final dilutions.

**Figure 2.**
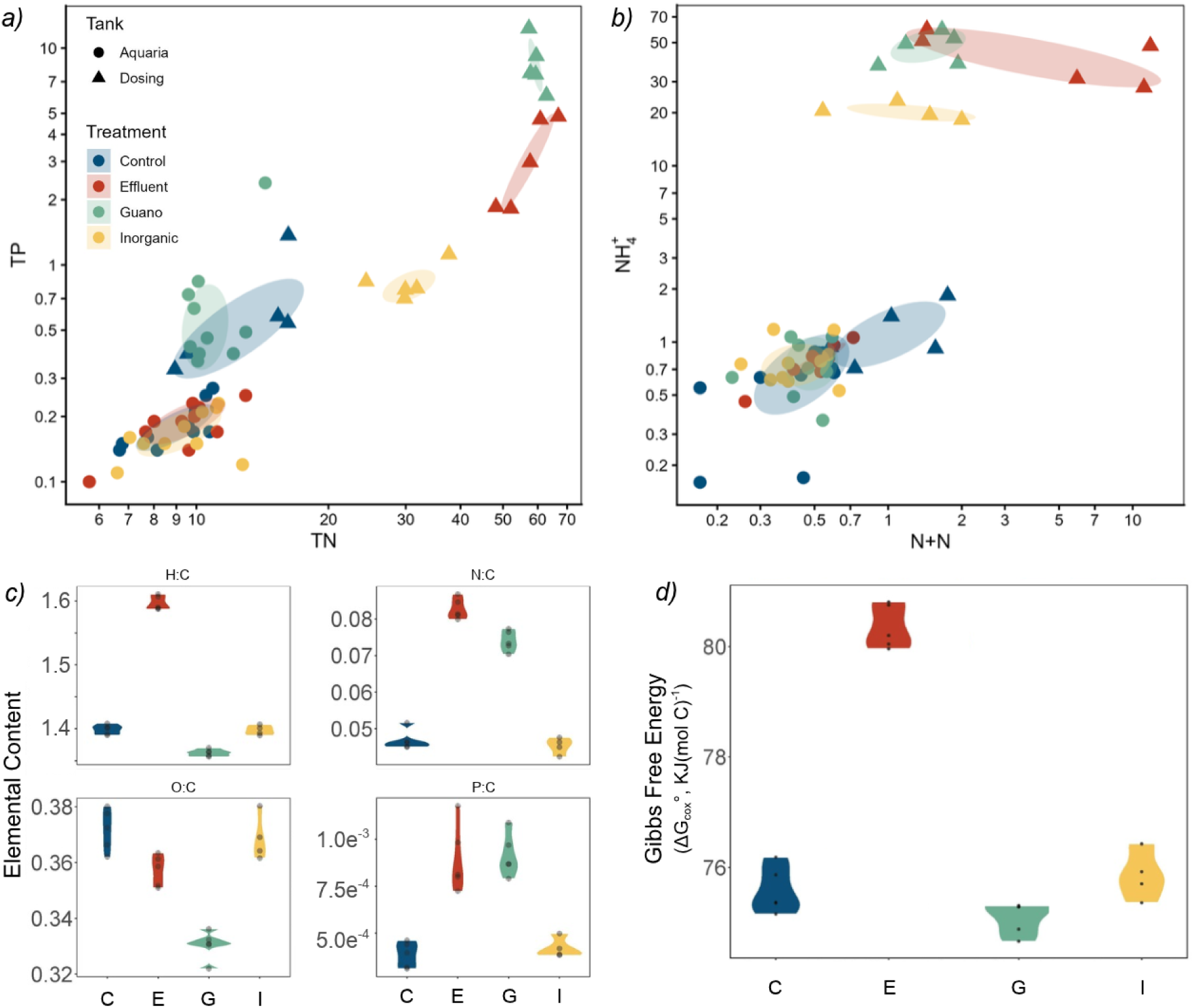
Treatment stability of nutrient and organic matter composition of both dosing and aquarium water. Molar concentrations (µmol L^-1^) of total nitrogen (TN) and total phosphorus (TP) (**a**) and nitrate + nitrite (N+N), and ammonium (NH_4_^+^) (**b**) in the concentrated dosing containers (triangles) and the treatment aquaria that held the corals (circles). Shaded ellipses contain 50% of the bivariate data to illustrate distributions throughout the 3 experiment phases. (**c**) Elemental ratios within each dosing container calculated as ion abundance weighted means (calculations fully explained in the Supplemental Methods section); (**d**) Oxidation potential energy yield (Gibbs free energy of carbon oxidation) of the dissolved organic matter within each treatment inferred from the ion intensity-weighted mean nominal oxidation state of carbon (NOSC).

Four 20 L polycarbonate carboys served as dosing containers for each treatment. Daily, containers were filled with 20 L of filtered (<200 μm), UV-sterilized seawater and thawed concentrated nutrient enrichment aliquots to achieve target dilutions. Concentrated nutrient sources or UV-sterilized seawater (Control) were delivered to each aquarium by continuous peristalsis (Masterflex Ismatec) at 0.11 L h⁻¹. Filtered seawater (<200 μm) was simultaneously delivered at 0.89 L h⁻¹, resulting in a total flow rate of 1 L h⁻¹ and a 6 h aquarium turnover rate.

Each aquarium contained a small recirculating pump (Pulaco 95GPH 5W Mini Pump) to ensure mixing. Silicone tubing used to distribute treatments and seawater was kept at equal lengths across aquaria to minimize variation in delivery time and uptake due to fouling. To minimize fouling, coral plugs, aquaria, tank blocks, and dosing containers were scrubbed, and silicone delivery lines were cleaned with bleach and subsequently leached with deionized water every other week.

### Temperature regulation and manipulation

The experiment ran for 80 days across three phases: nutrient acclimation (days 1–40), thermal stress/bleaching (days 41–55), and post-bleaching recovery (days 56–80). These phases describe the experimental timeline for both ambient and heated corals, although ambient corals were not exposed to elevated temperatures. During the first 40 days (20 July–27 August 2023), tank blocks remained unheated (26.9 ± 0.6 °C for *M. capitata* and 26.8 ± 0.8 °C for *P. compressa*) to acclimate corals to nutrient enrichment treatments. On day 40, temperatures in heated tank blocks were gradually increased by 4 °C from ambient (∼27 °C) to ∼31 °C (∼1 °C per day over 4 days). Due to rapid visual color loss, temperatures were reduced by ∼1 °C to ∼30 °C on day 47 (*M. capitata*) and day 50 (*P. compressa*) to reduce acute thermal stress while maintaining a ∼3 °C difference between ambient and heated tanks. Average temperatures during bleaching were 30.7 ± 0.8 °C (heated) and 27.3 ± 0.4 °C (ambient) for *M. capitata*, and 30.8 ± 0.9 °C (heated) and 27.2 ± 0.5 °C (ambient) for *P. compressa* (Figure 1c, Figure S1b). Temperatures returned to ambient on day 55. Throughout the experiment, corals were shaded to 70% of natural irradiance. Photosynthetically active radiation (PAR) was measured using an Odyssey PAR logger in the center of each tank block (*M. capitata*: 121 ± 28 µmol photons m⁻² s⁻¹; *P. compressa*: 141 ± 37 µmol photons m⁻² s⁻¹). PAR did not differ between ambient and heated tank blocks (*M. capitata*: *p* = 0.07; *P. compressa*: *p* = 0.28; Figure S1a).

### Characterizing nutrient enrichment sources and drawdown

To assess nutrient source stability in dosing containers and nutrient drawdown in aquaria, water samples were collected from dosing containers and representative aquaria at the end of nutrient acclimation (day 40), bleaching (day 55), and recovery (day 80). Samples were filtered through sample-flushed (50 mL) Millipore Sterivex cartridges (0.22 µm polyethersulfone) and analyzed for dissolved inorganic nutrients by segmented flow injection analysis, dissolved organic carbon (DOC) by high-temperature catalytic oxidation, and dissolved organic matter composition by solid-phase extraction (SPE) and liquid chromatography tandem mass spectrometry (LC-MS/MS). Nutrient samples were immediately frozen at −20° C until analysis at the University of Hawaiʻi at Mānoa School of Ocean and Earth Science and Technology Analytical Laboratory (S-LAB) using a Seal Analytical AA3 HR Nutrient Autoanalyzer to quantify total nitrogen (TN), total phosphorus (TP), phosphate (PO₄³⁻; detection limit = 0.018 and coefficient of variance = 0.4%), nitrite + nitrate (N+N; detection limit = 0.006 and coefficient of variance = 0.3%), ammonia (NH₄⁺; mean detection limit = 0.073 and coefficient of variance = 1.7%), and silicate (SiO₄²⁻). DOC aliquots were immediately acidified to pH 2 (12N HCl, ACS grade) and stored in acid-washed amber vials at room temperature in darkness until analysis at S-LAB using a Shimadzu High-Temperature TOC-L Combustion Analyzer. SPE dissolved organic matter was recovered from acidified filtrate using Priority Pollutant (PPL) cartridges and processed following previously described methods [48,49]. Cartridges were activated with LC-MS-grade methanol (MeOH), followed by two rinses with ultra-high-performance LC (UHPLC)-grade water acidified to pH 2. Sample water (500 mL) was loaded at 8 mL min⁻¹, desalinated with three rinses of acidified UHPLC water, and stored at −80 °C for 12 months before shipment to the University of California San Diego for further processing.

### Untargeted mass spectrometry data curation

Solid-phase extracted dissolved organic matter in each dosing container was analyzed for broad chemical composition using UPLC (C18 core-shell column) electrospray ionization (ESI+) mass spectrometry on a Vanquish Flex UHPLC system coupled to an Orbitrap Exploris 240 (Thermo Fisher Scientific, Bremen, Germany). Following previously described methods [48], thawed PPL cartridges were dried under N_2_ gas, eluted in LC-MS grade MeOH, dried via vacuum centrifugation and redissolved in 100 µL MeOH:UHPLC-water:formic acid (80:20:1). Mass spectrometry analysis, summarized here and fully explained within the Supplemental Methods, was done at the University of California, San Diego following previously described methods [49,50]. Untargeted tandem mass spectrometry data were processed using publicly available software: Consensus ion feature finding was performed with MzMine 4 (v4.1.0; Pluskal et al., 2010), and ion feature elemental composition was predicted using the *in silico* software SIRIUS 6 (v6.0.0; Ludwig et al., 2020). The relative abundance of each enriched ion feature (see Supplemental Methods) was calculated as their feature intensity divided by the sum feature intensity within each sample and angularly (square root then arcsin) transformed to approximate a gaussian distribution prior to any statistical tests.

### Coral physiological parameters

To quantify symbiont densities and total chlorophyll content, we destructively sampled two ramets from each colony; one after the bleaching period (day 55, n = 72 fragments species^-1^) and one after the recovery period (day 80, n = 72 fragments species^-1^), and stored fragments at -20°C. Coral tissue was removed from skeletons using an airbrush and 25 mL of MilliQ water [53]. The resulting slurry (host + symbionts) was homogenized using a mechanical homogenizer and processed following established methods [54]. Symbiont densities were quantified by microscopy using a haemocytometer (n = 4 sample^-1^). Total chlorophyll (*a* + *c_2_*) of symbiont cells was extracted in 100% acetone (-20°C, 24h) and measured using spectrophotometry [55]. Photochemical efficiency was assessed on a third ramet from each colony using Pulse-Amplitude Modulation (PAM) fluorometry to estimate the maximum quantum yield of dark-adapted photosystem-II reaction centers (F_v_/F_m_). F_v_/F_m_ was measured weekly on the same specific ramet from each genet in each of the 8 temperature-nutrient treatment combinations throughout the full 10 week duration of the experiment (8 treatments times 9 genets yields n = 72 fragments species^-1^). Measurements were taken after sunset following a minimum of 60 minutes of dark adaptation using an imaging PAM (Walz MAXI i-PAM). Coral growth (i.e., net calcification) was measured on the same ramet at the beginning of the experiment (day 1) and the end of the recovery phase (day 80) using the buoyant weight method and the density of aragonite (2.93 per cm^3^) to calculate changes in dry weight from buoyant weight measurements [55]. Symbiont cell density and total chlorophyll were normalized to the holobiont biomass (g gdw^-1^ calculated as the ash-free dry weight: difference in dry mass and burned mass of the slurry, and skeletal growth was normalized to the surface area (g cm^-2^ measured using the wax-dipping method [56]). Additional methods can be found in the Supplemental Methods.

### Statistical analysis

To characterize differences in dissolved nutrient composition among enrichment sources, dosing container concentrations were compared using linear mixed effects models, with nutrient treatment as a fixed effect and time as a random effect. The two tank blocks were treated as independent replicates, each with a separate dosing system. Models were fit using the *lmer* function in the *lme4* package [57]. To assess nutrient composition following drawdown in aquaria, analyte concentrations were compared among nutrient treatments and temperatures at each sampling time using linear mixed effects models, with nutrient treatment and temperature as fixed effects and species as a random effect. Type II ANOVA was used to evaluate the independent effects of each fixed factor while accounting for the other main effect, as models did not include interaction terms. Tukey *post hoc* comparisons using the *emmeans* function [58] identified pairwise differences among fixed effects.

Linear mixed effects models were used to assess the individual and interactive effects of nutrient treatment and temperature on symbiont density and total chlorophyll at the end of bleaching (day 55) and recovery (day 80), as well as changes in coral dry weight from day 1 to 80. Symbiont density and total chlorophyll were log_10_-transformed, while coral growth was untransformed. Separate models were constructed for each physiological parameter, with nutrient treatment, temperature, and their interaction as fixed effects and coral genotype as a random effect. Type III ANOVA evaluated the significance of each fixed effect while accounting for all other model terms, including the interaction. Model terms were specified in the following order: nutrient treatment, temperature, and nutrient treatment × temperature. Tukey *post hoc tests* were used to determine differences between the individual fixed effects on each physiological parameter. Model assumptions of normality and homoscedasticity were assessed visually using quantile-quantile and residual plots; data were log-transformed where necessary to meet these assumptions.

Photochemical efficiency (F_v_/F_m_) was assessed using a generalized additive model (GAM) with the *gam* function in the *mgcv* package [59], which accommodates non-linear relationships in time series data. For each species, three models were compared: 1) a single global smoother fit to all data (i.e. one overall time trend shared across treatment-temperature combinations); 2) a global smoother with a parametric treatment:temperature interaction, allowing different intercepts among combinations; and 3) a factor-smooth term providing separate smoothers for each treatment:temperature combination, with treatment:temperature-specific intercepts [12]. Models were compared using Akaike information criterion (AIC), with the lowest AIC determining model selection (Table S11). The magnitude and timing of significant differences between treatments were assessed using the *get_difference* function in *tidygam* [60], which identifies regions where the difference between two condition-specific smooths, *s*(treatment 1) − *s*(treatment 2), is greater than zero, without including treatment smooth confidence intervals. This identified when and by how much F_v_/F_m_ differed among treatment-temperature combinations over time. Temporal trends were visualized using predictions from the fitted GAM generated with the *predict_gam* function in *tidygam*, using treatment:temperature as both a main effect and factor-smooth term to generate predicted F_v_/F_m_ values over time for each combination.

### Data availability

Analyses were conducted using R version 4.5.1 (R Core Team, 2025), data and code are available at GitHub (https://github.com/jessicaglazner/NASTE) and will be archived via Zenodo following peer review. The Untargeted LC-MS/MS dataset MSV000096609 is publicly available and accessible through the MassIVE repository via: https://massive.ucsd.edu/ProteoSAFe/dataset.jsp?task=3b560004163a4d0f9474e278dcbcd841 The Untargeted LC-MS/MS dataset MSV000096609 is publicly available and accessible through the MassIVE repository via: https://massive.ucsd.edu/ProteoSAFe/dataset.jsp?task=3b560004163a4d0f9474e278dcbcd841

## Results

### Bulk chemical characteristics of dosing treatments

The four dosing treatments had distinct chemical profiles that were stable over time (Figure 2 a, b). Concentrations of nearly every analyte (TN, TP, nitrate, ammonium, phosphate, and DOC) differed significantly among the four treatments (p < 0.02; Table S5); dissolved organic nitrogen (DON) was the exception and did not differ by treatment (p = 0.636). All three nutrient treatments (Effluent, Guano, Inorganic) were significantly enriched in TN and ammonium relative to the controls (p < 0.001). While both organic nutrient enrichment treatments (Guano and Effluent) were significantly enriched in TP and phosphate (p < 0.01), the Inorganic treatment TP and phosphate levels were only marginally enriched relative to the Controls. Both the Guano and Effluent treatments were significantly enriched in TN, ammonium, and DOC beyond both the Inorganic and Control treatments, with the Effluent treatment additionally enriched in N+N above all other treatments and the Guano treatment additionally enriched in TP and phosphate above all other treatments (Table S6). Temporal variance partitioned (random effect of time) was negligible for ammonium and TN, and less than 35% for the remaining parameters

### Dissolved organic matter elemental characteristics of dosing treatments

The stoichiometry (ion abundance-weighted) of dissolved organic matter captured using solid-phase extraction (SPE-DOM) were differentially enriched in the organic dosing treatments (Guano and Effluent, p < 0.001) while the Control and Inorganic treatments did not differ (p > 0.05, Figure 2c). Consistent with bulk measurements of N and P (Figure 2a), SPE-DOM in the the two organic nutrient enrichment treatments (Guano and Effluent) was nearly twice as enriched in both nitrogen and phosphorus content (p < 0.001), whereas the Effluent treatment was significantly enriched in hydrogen (p < 0.001) and the Guano treatment significantly depleted in oxygen (p < 0.001) content. The Gibbs Free energy of oxidation of carbon estimated from the nominal oxidation state of carbon in SPE-DOM molecular formulas [61] was significantly enriched in the Effluent treatment (p < 0.001), indicating more reduced organic carbon within Effluent SPE compounds (Figure 2d).

### Dissolved nutrient and organic matter characteristics of the coral aquaria

Despite significant differences between treatments in the dosing stock concentrations of N+N, NH_4_^+^, DOC, and DON (Table S6), there were no concentration differences between nutrient treatments in the coral aquaria (Figure 2a, b, Table S7). This indicates that there was a significant drawdown of these nutrients across all treatments over the 6 hour residence time. In contrast, TP and PO_4_^3-^ remained relatively enriched in the Guano aquaria compared to all other treatments, suggesting excess phosphate; indeed, there was a greater proportional drawdown (the ratio of the concentration delivered into the aquaria to the measured concentration in the aquaria) of PO_4_^3-^ than DIN in the Control, Effluent, and Inorganic treatments, but a greater proportional drawdown of DIN than PO_4_ ^-^ in the Guano treatment (Figure S5).

Heat significantly increased the concentration of TN, DOC, and DON in all nutrient treatments during the thermal stress period, indicating that corals were releasing dissolved organic matter when under heat stress (Table S7). Further, the DON:DOC ratio in the treatment aquaria of both species increased under thermal stress, suggesting the released dissolved organic matter was enriched in nitrogen relative to carbon (Table S8).

### Nutrient enrichment effects on Symbiodiniaceae at ambient temperatures

To understand the effects of nutrient enrichment source on symbionts, we first compared symbiont densities, total chlorophyll, and photochemical efficiency of only the corals in the ambient temperature treatment tank blocks (those never exposed to heating). Symbiont densities of ambient *M. capitata* and *P. compressa* did not differ among treatments at either timepoint (Fig 3a,c, Table S13, S14). Total chlorophyll was significantly different between nutrient treatments in the non-heated *M. capitata* on day 55 (p < 0.01, Figure 3b, Table S13), with significantly higher chlorophyll in the Guano treatment compared with the Inorganic (p < 0.01) and Control (p = 0.05) treatments (Figure 3b), but no significant difference between Effluent and any of the other treatments (p > 0.05). There was no significant effect of enrichment on total chlorophyll for *M. capitata* on day 80 (Figure 3b), or for either timepoint for *P. compressa* (Figure 3d, Table S13, S14). The photochemical efficiency (F_v_/F_m_) of non-heated *M. capitata* did not differ among treatments during the entire 80 days of exposure (Figure 4a, S6b), but *Porites compressa* F_v_/F_m_ was enriched in Guano and Effluent relative to the Inorganic and Control treatments towards the end of the experiment during the recovery phase (Figure 4b, S7b). Taken together, while we observed some enrichment in chlorophyll of *M. capitata* in the Guano treatment midway through the experiment and enrichment in the photochemical efficiency of *P. compressa* in the Guano and Effluent treatments towards the end of the experiment, nutrient enrichment had marginal effects on symbiont dynamics in these two coral species.

**Figure 3.**
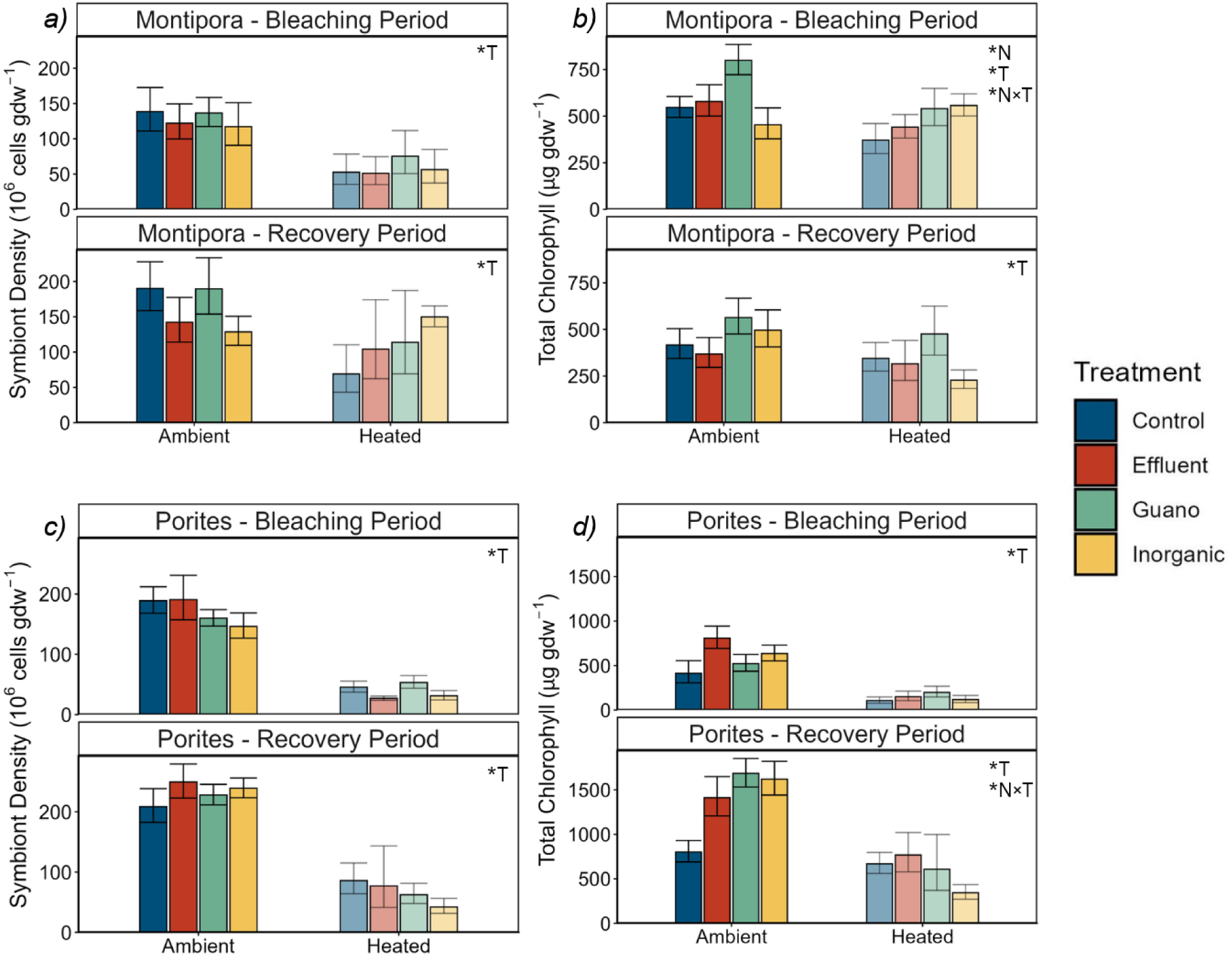
Nutrient enrichment and thermal stress/recovery impacts on symbionts. Symbiont density (**a, c**) and total chlorophyll (*a* + *c_2_*) (**b, d**) measured on day 55 at the end of maximum heat stress (Bleaching Period) and on day 80 (Recovery Period) after post-thermal stress recovery (heated corals only). Nutrient treatments are shown in different colors with hues representing ambient (*dark*) and heated (*light*) treatments. Bars represent mean values (±SE, n_symbiont density_ = 33-40, n_chlorophyll_ = 64-72). Significant effects noted with an asterisk (*) for nutrient treatment (*N), temperature (*T), and the interaction of nutrient × temperature (*N×T).

**Figure 4.**
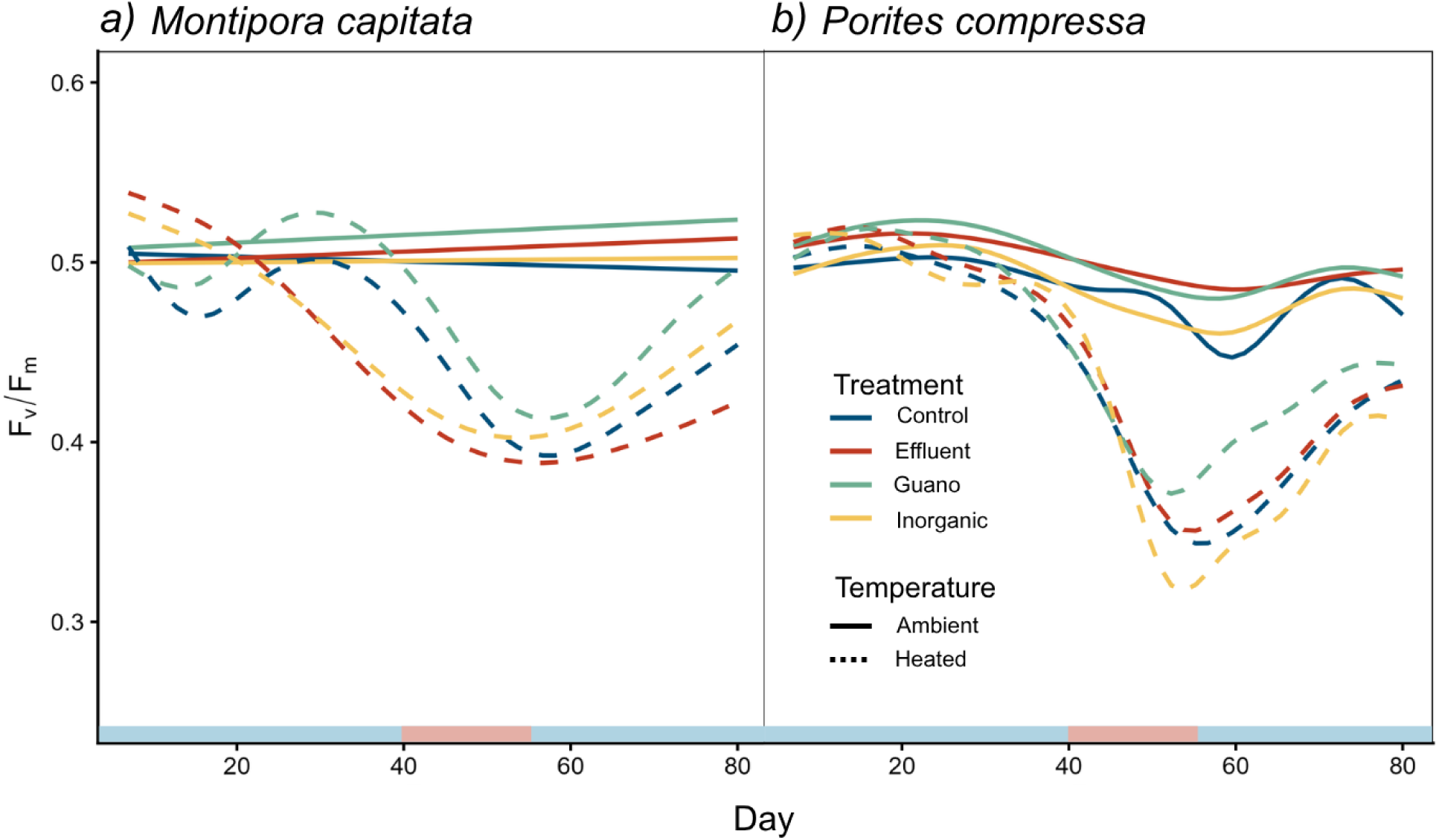
Effects of heating and nutrient enrichment on photochemical efficiency (F_v_/F_m_) of (a) *M. capitata* and (b) *P. compressa*. Lines represent the best-fit generalized additive model. Line colors are the different nutrient treatments, with line types representing ambient (*solid*) or heated (*dashed*) temperature treatments. Shaded blue (*ambient*) and red (*heated*) bars along the x-axis indicate the temperature treatment for the heated corals.

### Symbiodiniaceae response to heat stress and nutrient enrichment

Following differential exposure to heat stress (day 40-55), symbiont density and chlorophyll in both coral species was significantly reduced by temperature (p < 0.001, Figure 3, Tables S13, S14). There were some nutrient enrichment effects in *M. capitata:* symbiont density did not differ among nutrient treatments (p = 0.554, Figure 3a, Table S13), but total chlorophyll was significantly affected by nutrient treatment (p < 0.01) and a significant interaction between treatment x temperature was detected (p = 0.025, Figure 3b, Table S13): heated Inorganic corals had higher chlorophyll relative to the heated Control corals (p = 0.032, Figure 3, Table S13). Temperature-specific estimated marginal means during the bleaching period indicated that *M. capitata* chlorophyll in both the Guano and the Control treatments were significantly different between ambient and heated temperatures (p = 0.008, p = 0.009, respectively). There were no nutrient enrichment effects on *P. compressa* symbiont density or total chlorophyll during the bleaching period (p > 0.05, Table S14). After the recovery period (day 55-80), heated corals in both species maintained significantly reduced symbiont densities (p < 0.01) and total chlorophyll (p < 0.01, Figure 3, Table S13). There were no significant nutrient effects in *M. capitata* for either symbiont density or total chlorophyll during the recovery period. In *P. compressa*, a significant interaction effect (p < 0.01, Table S14) indicated chlorophyll increases in the three nutrient enriched treatments relative to control corals in the ambient temperature condition (Figure 3d).

Both corals demonstrated species-specific and non-linear reductions in F_v_/F_m_ in response to the introduction of heat on day 40. In heated *M. capitata*, there was a significantly greater depression of F_v_/F_m_ in the Effluent and Inorganic treatments relative to the Guano treatment (35% and 22%, respectively) during early heating (day 44), while the Control treatment had an intermediate response to heat (Figure 4a, S6c). However, at max heat stress (day 55) the F_v_/F_m_ was not different among treatments in heated corals, suggesting that *M. capitata* experienced similar bleaching severity, regardless of nutrient enrichment exposure (Figure 4a, S6c). During the recovery phase (day 56-80), the Guano-treated *M. capitata* recovered more rapidly than the Effluent treatment, demonstrated through a steeper positive slope and a significantly higher F_v_/F_m_ (Figure 4a, S6c). Further, heated *M. capitata* in the Guano treatment were the first to recover F_v_/F_m_ to levels comparable to their ambient counterparts, whereas the Control and Inorganic treatments recovered more slowly. In contrast, heated *M. capitata* in the Effluent treatment remained significantly lower than their ambient counterparts at the end of the recovery phase (Figure 4a, S6a). The photochemical efficiency of heated *P. compressa* declined (day 40-44) with an average reduction in F_v_/F_m_ from 10-16% across treatments. At the end of the heating period (day 55), F_v_/F_m_ values had declined by 29-35%, but differed among treatments: the Guano treated corals maintained significantly higher F_v_/F_m_ values than the Control and Inorganic treatments (Figure 4b, S7c). At the start of the recovery phase (day 56), the Guano treated corals began increasing F_v_/F_m_ earlier and more rapidly and were significantly higher than the other treatments (Figure 4b, S7a). The heated corals in the Effluent treatment performed no differently than the Control treatment through the entire bleaching and recovery process. At the end of the recovery phase, all heated *P. compressa* corals had similar F_v_/F_m_ values, but remained significantly lower than the ambient corals (8-13%; Figure 4b, S7a, c).

### Coral growth response to heat stress and nutrient enrichment

Growth of both *M. capitata* and *P. compressa* was unaffected by nutrient treatment (p = 0.571 and p = 0.370, respectively), but was significantly suppressed by temperature (p < 0.01, and p < 0.001, respectively, Figure S8, Table S13, S14).

## Discussion

To our knowledge, this is the first experiment to test the effects of complex nutrient enrichment on reef corals alone or in combination with thermal stress in a controlled experimental setting. The different nutrient treatments altered both the inorganic nutrient composition and the elemental composition and energetic quality of the DOM pool (Figure 2). While coral growth and the quantity of symbiont cells and pigments was largely unaffected by nutrient treatment (Figure 3, S5), symbiont function was influenced by nutrient treatment. Bleached corals maintained and recovered photochemical efficiency under Guano enrichment significantly better than corals in the other treatments (Figure 4). Our results show that natural nutrient subsidies benefit corals through bleaching and recovery, while anthropogenic nutrient subsidies do not.

### Natural and Anthropogenic Nutrient Enrichment Alter Seawater Chemistry

The chemical compositions (dissolved inorganic nutrients, DOM, and elemental composition analysis) of each nutrient treatment were distinct but temporally-stable. Notably, the Guano treatment had significantly higher TP and PO_4_^3-^ concentrations than the other treatments, providing corals with nutrient enrichment that supports cellular function [42–44,62]. While the Effluent treatment had higher N+N due to nitrification that occurred during storage, the dominant nitrogen species across all treatments was NH_4_^+^. Prior work has demonstrated contrasting effects of NH_4_^+^ and NO_3_^-^ on coral health metrics, with NH_4_^+^ having a net positive or neutral effect whereas NO_3_^-^ has a net negative effect [21,41]. As all nutrient treatments were dominated by NH_4_^+^, we conclude that the treatment differences we observed were not driven by nitrogen species or elevated oxidative stress caused by NO_4_^-^ enrichment.

The differences we observed in DOM composition among nutrient treatments may have implications for both coral nutrition and microbial metabolism. Elevated organic nitrogen and phosphorus in the Guano and Effluent treatments represent potentially bioavailable nutrient sources for coral holobionts [63,64]. Differences in the oxidation state of DOM may influence microbial processing. The chemically reduced organic compounds in the Effluent treatment provide greater energetic potential during microbial catabolism and may support increased microbial activity and organic matter remineralization [65]. However, enhanced microbial utilization of DOM can also increase oxygen consumption, potentially creating unfavorable conditions for corals [66]. Thus, differences in the elemental and energetic composition of DOM among nutrient enrichment sources may influence coral physiology through both direct nutritional pathways and indirect effects on microbial metabolism.

### Seabird guano supports coral recovery post-bleaching

Seabird guano exposure offered corals bleaching resistance and enhanced post-thermal stress recovery. While symbiont densities and total chlorophyll were similar across treatments during bleaching and recovery, corals maintained higher photochemical efficiency during heat stress and a more rapid recovery of F_v_/F_m_ in both species under Guano enrichment. Further, in an adjacent project, *M. capitata* demonstrated enhanced Net Primary Production (NPP) through bleaching and recovery under Guano enrichment [67]. This decoupling of symbiont density and total chlorophyll from photochemical performance and NPP suggests the seabird guano subsidy supported the functional capacity of the remaining symbiont population, rather than preventing symbiont loss or pigment degradation. Nutrient availability can influence photosynthetic electron transport and alternative electron flow in coral symbionts, potentially facilitating the dissipation of excess excitation energy and reducing PSII photoinhibition [68]. Alternative electron transport pathways have been hypothesized to contribute to photoprotection under thermal and high-light stress [69], and the enhanced photochemical performance observed in guano-treated corals may reflect improved regulation or recovery of photosynthetic processes, although the specific mechanisms underlying this response remain unresolved.

We reason that elevated phosphorus concentrations in the Guano treatment supported coral thermal resilience and recovery. Indeed, a higher proportion of DIN was drawn down in the Guano treatment relative to DIP (Figure S5), indicating that DIN was the limiting resource, but that corals had ample DIP to maintain cellular functions. Corals are better adapted to withstand N-limitation than P-limitation, potentially due to the ability to recycle metabolic waste or through symbiotic N-fixing microbes [44,62,70]. Thus, alleviation of P-limitation in the Guano treatment may have supported cellular processes underlying enhanced photochemical efficiency in both *M. capitata* and *P. compressa*. Corals have been observed to increase phosphate uptake during thermal stress to maintain photochemical efficiency and to avoid bleaching [43]. The availability of DIP in the Guano treatment protected these corals from phosphate limitation, which has been shown to impair photosystem II (PSII) repair capacity and thylakoid membrane structure in Symbiodinium [42,44], indicating that the phosphate-replete guano was supporting PSII recovery and the resolution of photoinhibition post-bleaching.

### Seabird guano is a beneficial nutrient subsidy within an intact ecosystem

While the benefits of DIP and a balanced N:P are well-studied, seabird guano is a complex nutrient source containing organic matter, trace elements, and other compounds that could be providing additional effects on *M. capitata* and *P. compressa* photophysiology. Although recent work has demonstrated that remote reefs under seabird guano enrichment demonstrate greater resilience to thermal stress events [20], it has remained unclear if there is something inherently beneficial about guano as a natural nutrient subsidy compared to anthropogenic nutrient sources, or if the increased resilience was due to the ecological context these remote reefs occur in. Remote reefs near large seabird colonies have demonstrated rapid re-growth of remnant colonies post-bleaching [20], consistent with our experimental findings that seabird guano enhanced recovery post-bleaching compared to the other treatments. We observed the highest level of fouling in the Guano treatment aquaria (consistent with high DIP availability), demonstrating the importance of high herbivore biomass on reefs exposed to guano enrichment to maintain grazing pressure. Importantly, reefs exposed to seabird guano enrichment have demonstrated increased productivity, including increased herbivore biomass [33,71], which has helped these reefs recover post-bleaching [72,73]. Our results support these findings that corals can utilize available naturally-derived nutrients for increased health and thermal performance within an intact ecosystem.

### Effluent does not enhance bleaching recovery

Unlike the Guano treated corals, the Effluent treatment did not exhibit enhanced bleaching resistance or recovery. We obtained primary treated sewage effluent with the intention of mimicking OSDS (on-site sewage disposal system) effluent (e.g. cesspools) for our results to be ecologically relevant. The addition of anthropogenic nutrient enrichment was not beneficial in this context, particularly following disturbance. Effluent enrichment resulted in a more reduced and energetically rich SPE-DOM pool, potentially increasing the availability of energetically favorable organic substrates for microbial metabolism [65]. While this could lead to enhanced nutrient cycling in this treatment, there were no measured benefits to coral physiology. Indeed, while we did not detect any major negative effects when compared to the heated Control treatment, there was a distinct difference in coral thermal resilience compared to the natural nutrient source. Whereas remote islands are experiencing rapid recovery post disturbance, populated islands are slow to recover, making them more vulnerable to the increasing frequency of stress events. The small differences that we measured in this controlled tank experiment could interact with the additional local stressors on populated islands, such as overfishing [74] and other forms of terrestrial pollution [22], which could exacerbate the effects of chronic anthropogenic nutrient enrichment exposure.

### Complex nutrient enrichment sources may benefit symbionts in non-heated corals

Photophysiological responses were marginally enhanced under nutrient enrichment, but were coral species and nutrient treatment specific. Nutrient treatment had minimal effects on non-heated *M. capitata*, with only total chlorophyll having an elevated response to Guano nutrient enrichment on day 55. *P. compressa* photochemical efficiency was significantly higher in both the complex nutrient enrichment sources of Guano and Effluent than the Inorganic and Control treatments, indicating that complex nutrient enrichment sources may provide additional benefits to photochemical machinery. The significantly higher nitrogen and phosphorus content per molecule of the complex Guano and Effluent subsidies could have been rapidly remineralized by microbial metabolism and utilized by the corals in these treatments [65], supported by the significant draw down of the inorganic nutrients observed in the aquaria (Figure 2b). Notably, nutrient treatments did not affect *P. compressa* symbiont density and total chlorophyll, suggesting that while the quantity of symbionts and their pigments was unchanged by treatment, the performance of the symbionts was supported by the complex nutrient enrichment sources.

The experiment coincided with the warmest annual conditions and the seawater in the ambient aquaria reached 28° C, or 0.5° C above the mean monthly maximum (MMM, the local average sea surface temperature of the warmest month) of 27.5° C (National Data Buoy Center, NOAA) from days 40 to 60, inducing mild thermal stress in *P. compressa*. We observed a slight thermal stress response in the non-heated *P. compressa* corals demonstrated by lower symbiont densities, total chlorophyll, and F_v_/F_m_ across nutrient treatments during the bleaching period of the experiment compared to the recovery period. While the ambient *P. compressa* corals were experiencing mild thermal stress, the photochemical efficiency of the Guano and Effluent treatments was significantly higher than the Inorganic and Control treatments (Figure S7b), suggesting an additional potential benefit of the organic complex nutrient enrichment sources. The species specific response to mild heat stress aligns with previous findings that *P. compressa* demonstrates greater bleaching susceptibility than *M. capitata* [75], and our results demonstrate that the complex nutrient sources ameliorated the response to mild heat stress.

### Inorganic nutrient experiments fail to capture full effect of complex source

Prior to this study, tank experiments have utilized laboratory-grade inorganic nutrient salts to test the effects of nutrient enrichment on corals. However, inorganic nutrients are only one component of these complex sources, and these studies may not be capturing their comprehensive effects. Interestingly, the photochemical efficiency of our Inorganic treatment performed similarly or worse than the Control treatment across both ambient and heated temperatures, although symbiont densities and chlorophyll content in corals in the Inorganic treatment behaved similarly to the other treatments. Our results demonstrate the need for additional studies that use complex sources to further elucidate their effects on corals.

## Conclusion

We demonstrated that natural versus anthropogenic nutrient enrichment sources have contrasting effects on coral photophysiological performance and recovery post-disturbance. Under chronic nutrient exposure, non-heated corals responded positively to the complex nutrient enrichment sources, especially Guano. When thermally stressed, all corals experienced significant reductions in symbiont densities and total chlorophyll regardless of which nutrient treatment they were exposed to. However, photochemical efficiency was differentially affected by nutrient treatment, with corals under seabird guano enrichment demonstrating enhanced recovery in both species. In contrast, corals exposed to sewage effluent demonstrated bleaching resistance in *M. capitata*, but they did not exhibit the same capacity for post-bleaching recovery in either coral species. This has important management implications for populated islands aiming to reduce human-derived nutrient enrichment to reefs [76,77] and remote islands targeting invasive rat-removal to increase seabird populations [33,78].

## Acknowledgements

Corals collected under Division of Aquatic Resources SAP 2023-31. Guano collected under USFWS SUP permit number 12533-22026. This work was supported by PI-CASC grant G22AC00343 (to JGG), NOAA-NMFS Commerce, Dept-FED NOAA-National Marine Fisheries Service grant NA19NMF4540068 (to MJD), NSF Bio-Oce grant 1923877 (to CEN & MJD), NSF-OCE PRF grant 2308400 (to ZAQ), NSF-OCE grant 2516814 (to CBW and ZAQ), the Uehiro Center for the Advancement of Oceanography (to SKMC and RJM), the US Geologic Survey Water Resources Research Institute Program (WRRIP) grant administered through the UHM Water Resources Research Center (to JJB, CEN, and MJD), and the Gordon and Betty Moore Foundation GBMF12120 (to AMCR). This work was funded in part by a grant/cooperative agreement from the National Oceanic and Atmospheric Administration, Project 59:A/AS-1 which is sponsored by the University of Hawaiʻi Sea Grant College Program, SOEST, under Institutional Grant No. NA24OARX417C0024 from NOAA Office of Sea Grant, Department of Commerce. The views expressed herein are those of the author(s) and do not necessarily reflect the views of NOAA or any of its subagencies.

