## Supplemental Information for "Natural and anthropogenic nutrient enrichment differentially impact coral resilience to thermal stress"

### Methods

#### *Coral Fragment Disposition*

After the acclimation period and prior to application of enrichment sources at the beginning of the experiment, one fragment from each colony was sampled and frozen for later analysis. Fragments from each colony were placed in one of 24 treatment aquaria, and each aquaria was assigned to one of eight treatments. After four weeks of applied enrichment, half of the fragments were subjected to heat stress. Following the addition of temperature treatment for two weeks, one fragment from each colony in each of the eight treatments was sampled for later analysis. After four weeks of recovery at ambient temperature with continued enrichment treatment, a final fragment from each colony was sampled for later analysis. Two additional fragments from each colony in each treatment were resampled throughout the experiment for photoperformance and growth (Supplement Table S4).

#### *Temperature regulation and manipulation*

Water temperature was logged every 30 min in each aquarium using temperature loggers (Maxim High Resolution Thermochron iButton). A digital temperature controller system (Moes SOP20) with titanium 800-1000 watt heaters (Finnex) was used to elevate temperatures during the heating phase. Elevated temperature treatments levels (i.e., 31°C) were chosen to reflect moderate duration heat stress experiments (Grottoli et al., 2021), being 4°C over the MMM (maximum monthly mean, the average daily temperature of the warmest month) of 27°C for Kāne‘ohe Bay.

#### *Untargeted metabolomics processing and analysis pipeline*

Solid-phase extracted dissolved organic matter in each dosing container was analyzed for broad chemical composition using ultra-high performance liquid chromatography (UPLC; C18 core-shell column) electrospray ionization (ESI+) mass spectrometry (MS) on a Vanquish Flex UHPLC system coupled to an Orbitrap Exploris 240 (Thermo Fisher Scientific, Bremen, Germany). Following previously described methods (Petras et al., 2017), a standardized gradient elution with $H_20$ + 0.1% formic acid (Solvent A) and Acetonitrile + 0.1% formic acid (Solvent B) was used. Gradients increased from 5% to 50% B during the first 8 minutes and then increased from 50% to 99% B from 8-10 min. After a 3 min washout phase at 99% B the column was equilibrated at 5% for 3 minutes. Because of the higher lipid concentrations in coral tissue samples, the C-18 column was heated to 40˚ C to improve separation of metabolites across all samples. Ions were measured in data dependent acquisition MS/MS mode (range 150-1500 mass-to-charge ratio (m/z); Petras et al., 2017). A more detailed instrument methods settings is available within the supplementary material and within the public dataset MSV000096609 accessible through the MassIVE repository via: https://massive.ucsd.edu/ProteoSAFe/dataset.jsp?task=3b560004163a4d0f9474e278dcbcd841

.

Feature finding was performed with MzMine 4 (v4.1.0; Pluskal et al., 2010) and all the parameters for this study are listed in Supplemental Table S1. Features (defined as a detected ion signal (*m/z*) with a MS/MS spectra and retention time) were connected to spectrally similar features (defined as spectra with at least 4 matched peaks and a cosine score greater than 0.7) to form clusters of spectrally similar features (herein called subnetworks) using feature Based Molecular Networking (FBMN; Nothias et al., 2020) from the Global Natural Products Social Molecular Networking 2 (GNPS 2) online platform (Wang et al., 2016). The maximum size of a subnetwork was limited to 100. Features that were not spectrally similar to any other features (cosine score $< 0.7$) were left orphaned (herein called singe-loop nodes). SIRIUS 6 (v6.0.0; Ludwig et al., 2020) provided molecular formulae (SIRIUS and ZODIAC frameworks) for each feature using the parameters defined in Supplemental Table S2.

A total of 17,739 (in 1,945 subnetworks and 7,074 single-loop nodes) were identified by the MzMine feature finding. We removed background contaminants accumulated from sample preparation by comparing each feature ion chromatogram (XIC) intensity between samples and extraction blanks. Background features were defined as those which mean XIC across all samples was lower than twice the XIC found in any blank. We further identified and removed background subnetworks wherein more than 70% of the features in that subnetwork were identified as a background feature. After background feature and subnetwork removal, a total of 8,721 (in 1,277 subnetworks and 3,572 single-loop nodes) features remained. After the background feature removal, we annotated features as enriched if their average XIC intensity across timepoints was at least twice as abundant in at least one of the three treatments (effluent, guano, or inorganic) compared to the control in either dosing containers or aquaria. Within the aquaria this enrichment was assessed independently for each species (*Monitpora* and *Porites*) and temperature (ambient and heated); e.g. a feature that was only enriched within a single species only once heated would still be retained. After background removal and features were reduced to only enriched features, all feature relative abundances were calculated as their XIC divided by the sum feature XIC within each sample.

Following the equations described within Wegley Kelly et al. (2022), the nominal oxidation state of carbon (NOSC) was calculated for each feature (eq. 1):

$$NOSC = -\frac{-z + 4a + b - 3c - 2d + 5e - 2f}{a} + 4 \quad \text{(eq. 1)}$$

In eq. 1, z corresponds to the net charge of the organic compound and the subscripts a, b, c, d, e and f refer to the stoichiometric numbers of the elements C, H, N, O, P and S, respectively. The potential energy available within each feature if it were completely catabolized was calculated following LaRowe and Van Cappellen (2011) (eq. 2):

$$\Delta G^{\circ}_{COX} = 60.3 - 28.5 * NOSC \quad \text{(eq. 2)}$$

Elemental contribution of each metabolite in the sample was assessed by weighing each element to carbon ratio by the relative abundance of that metabolite. The elemental content and potential energy of the entire metabolome was calculated by taking the sum value of every metabolite elemental content and potential energy contribution within each sample.

### *Coral Physiology*

The information below provides additional details for each of the physiological parameters measured in this study.

Weekly measurements were taken on dark adapted corals at least 1 hour after sunset to ensure that PSII reaction centers were relaxed. A mark was made on the ceramic plug that each coral fragment was mounted on so that all PAM measurements were taken on the same location each week. The i-PAM was calibrated to both species prior to initial measurements, and settings were kept the same throughout the experiment. We used a saturation intensity of 8, saturation pulse width of 12, gain was 2, damping was 2, and measuring light intensity was 4. The average Fv/Fm values were extracted from the entire measured area of each fragment each week using the software ImagingWin (Version 2.56zn).

To reduce cell clumping, holobiont slurry was re-homogenized for 3 minutes immediately prior to synbiont cell counting using a mechanical homogenizer. A 1 mL aliquot of sample was removed and sheared through a 23-gauge needle before being loaded onto the haemocytometer. All symbiont density samples were counted by a single individual (JGG) to maintain consistency.

Chlorophyll samples were centrifuged to concentrate algal cells (5,000 rpm x 3 min) and supernatant was removed. The algal pellet was extracted in 100% acetone at -20°C in the dark for 24 hours. Extracted samples were measured using a 96-well glass microtiter plate at two absorbances ($\lambda$ = 630 nm and 663 nm, with a 750 nm internal blank) on a SpectraMax iD3 multi-mode microplate reader (Jeffrey & Humphrey, 1975). Total chlorophyll (µg mL tissue slurry-1) was obtained by summing chlorophyll *a* and $c_2$.

To calculate the ash-free dry weight (AFDW) of each sample, a 1 mL sub-sample of holobiont slurry was placed into a pre-burned and pre-weight aluminum pan. The sample was dried at 60°C for 24 hours and weighed to obtain dry mass. The samples were then burned in a muffle furnace at 450°C for 5 hours and cooled samples were re-weighed to obtain the burned mass. The difference between the dry mass and the burned mass is the AFDW of the organic fraction of the slurry, and was used to normalize symbiont density and total chlorophyll to the tissue biomass of each sample.

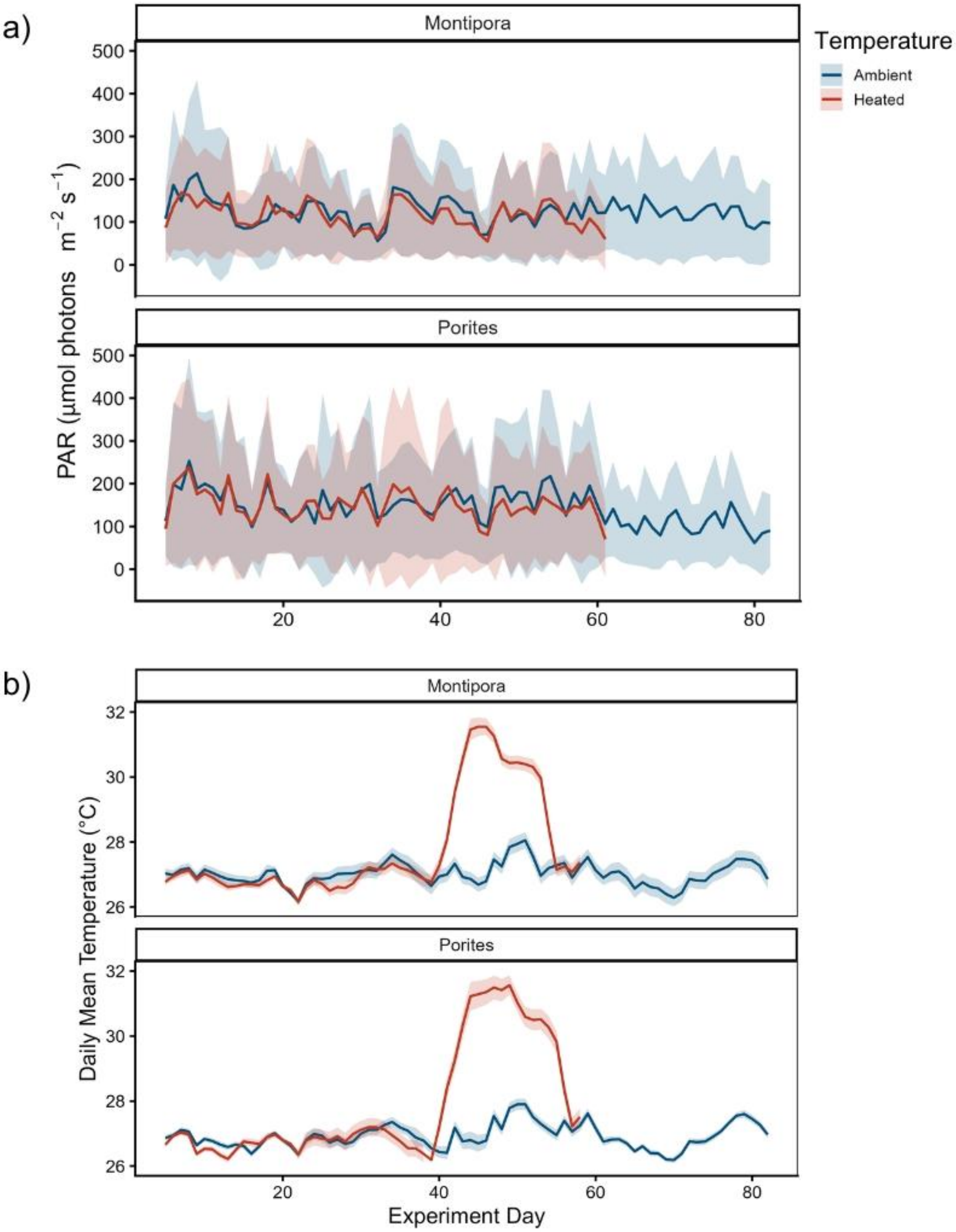



**Figure S1. (a)** Daily mean photosynthetically active radiation (PAR, μmol $m^{-2}$ $s^{-1}$) and **(b)** daily mean temperature (°C) and standard deviation (shaded area) of the ambient tanks (blue) and the heated tanks (red), the experiment was condensed into one tank block after the heat treatment (day 55) and all aquaria were returned to ambient temperature.

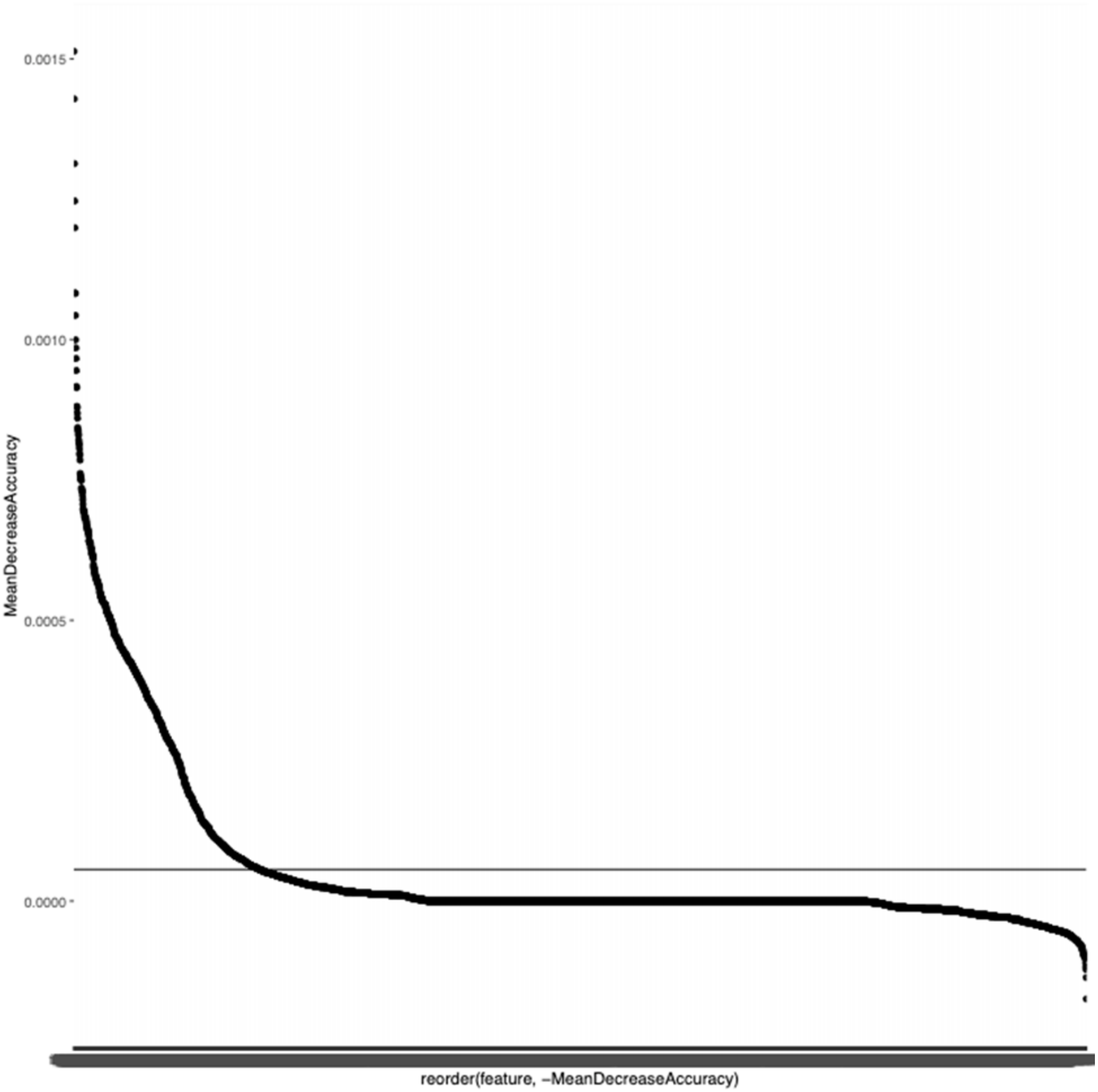


**Figure S2.** Mean decrease accuracy (MDA) scores from the random forest model used to predict features that drive treatment separation. The horizontal line represents the cutoff (average MDA scores) above which features are retained.

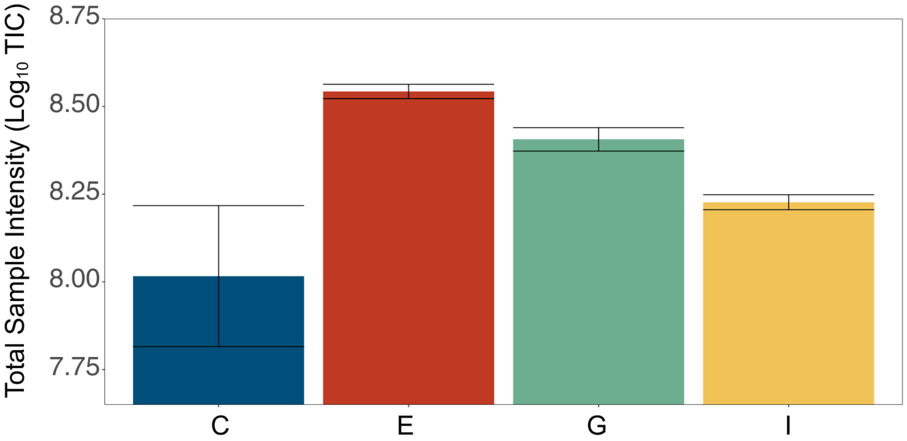


**Figure S3.** The total sample intensity (TIC) is the sum of all detected ion feature intensities by treatment, where C = Control, E = Effluent, G = Guano, and I = Inorganic treatments. Bars represent mean values (±SE).

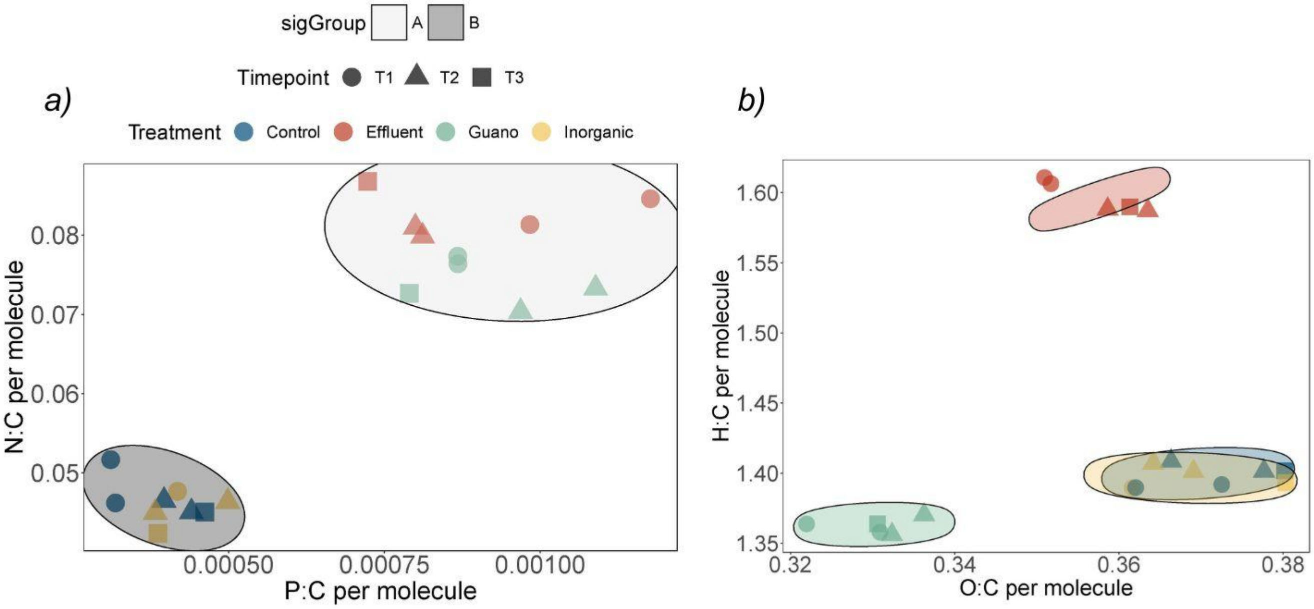


**Figure S4.** (**a**) Average enrichment treatment elemental ratios of P:C versus N:C and (**b**) O:C versus H:C weighted by metabolite relative abundance. Each point represents a single sampling timepoint with color denoting the different enrichment treatments.

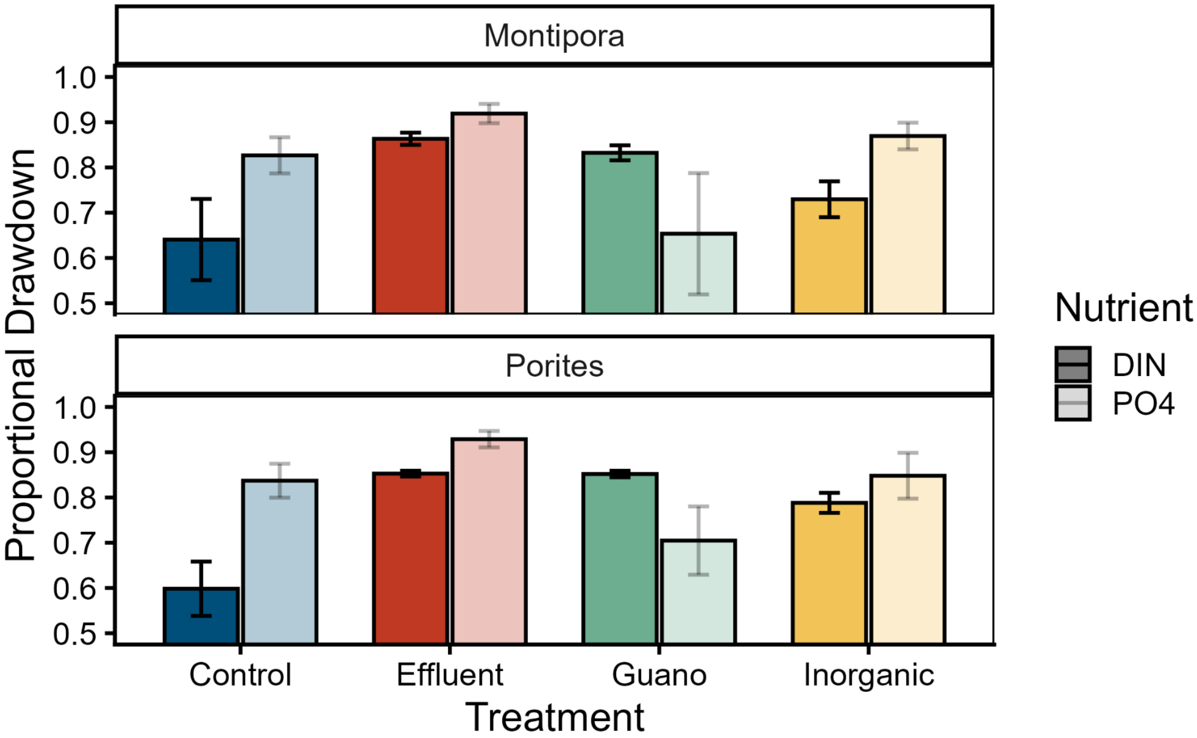


**Figure S5.** The percent drawdown of total inorganic nitrogen (DIN, nitrate + nitrite + ammonia) and phosphate (PO4) in each of the four nutrient treatments, calculated as a ratio of the concentration delivered into the aquaria to the measured concentration in the aquaria. Bars represent mean values (±SE).

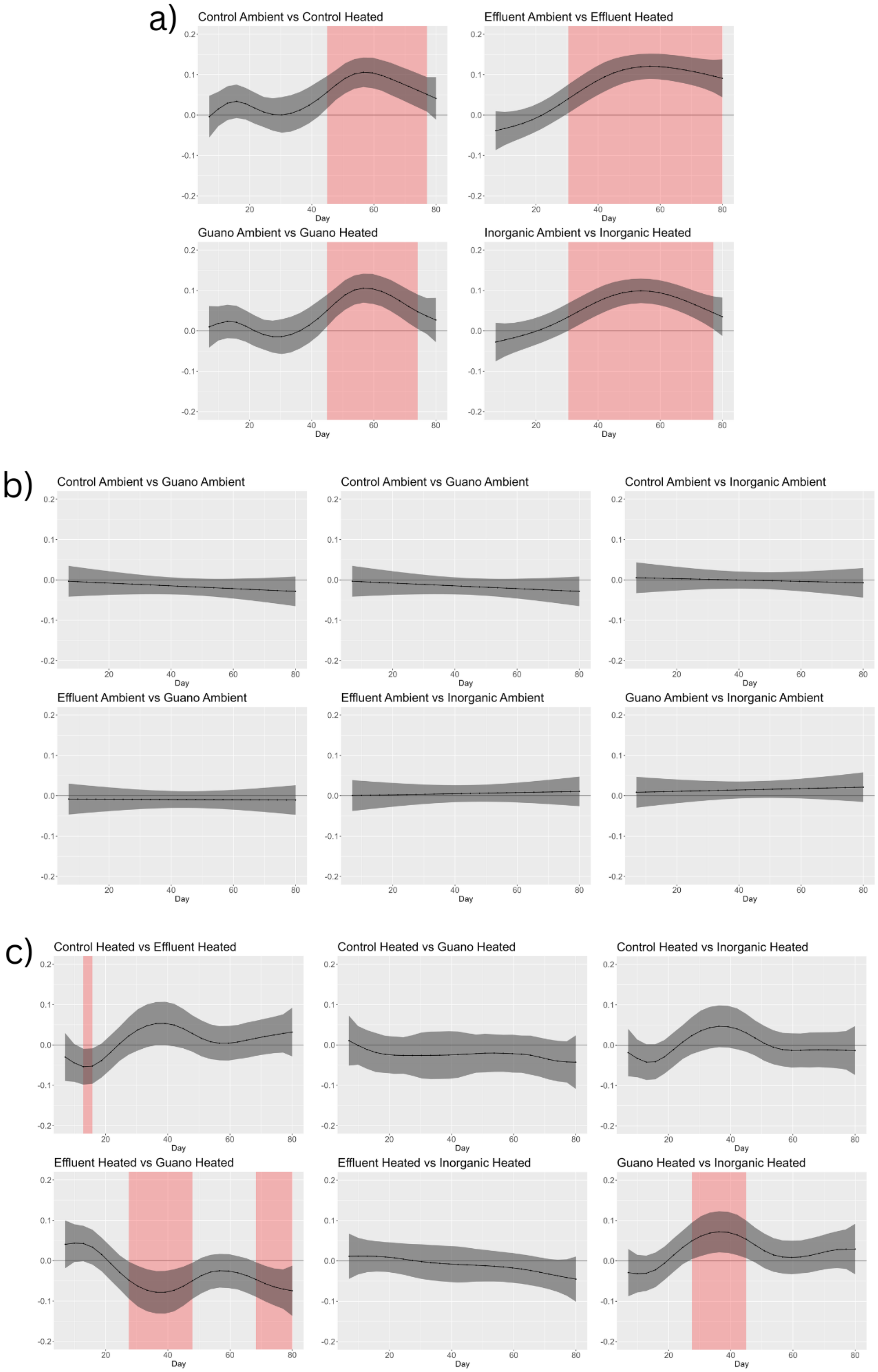


**Figure S6.** Model effects from *Montipora capitata* GAMs with treatment differences between smoothers for Fv/Fm **(a)** temperature effects in the same nutrient treatment, **(b)** nutrient treatment effects in the ambient temperature, and **(c)** nutrient treatment effects in the heated temperature. Significant differences between treatment-level smoothers are indicated by red shading in the regions that do not include zero ± model confidence intervals.

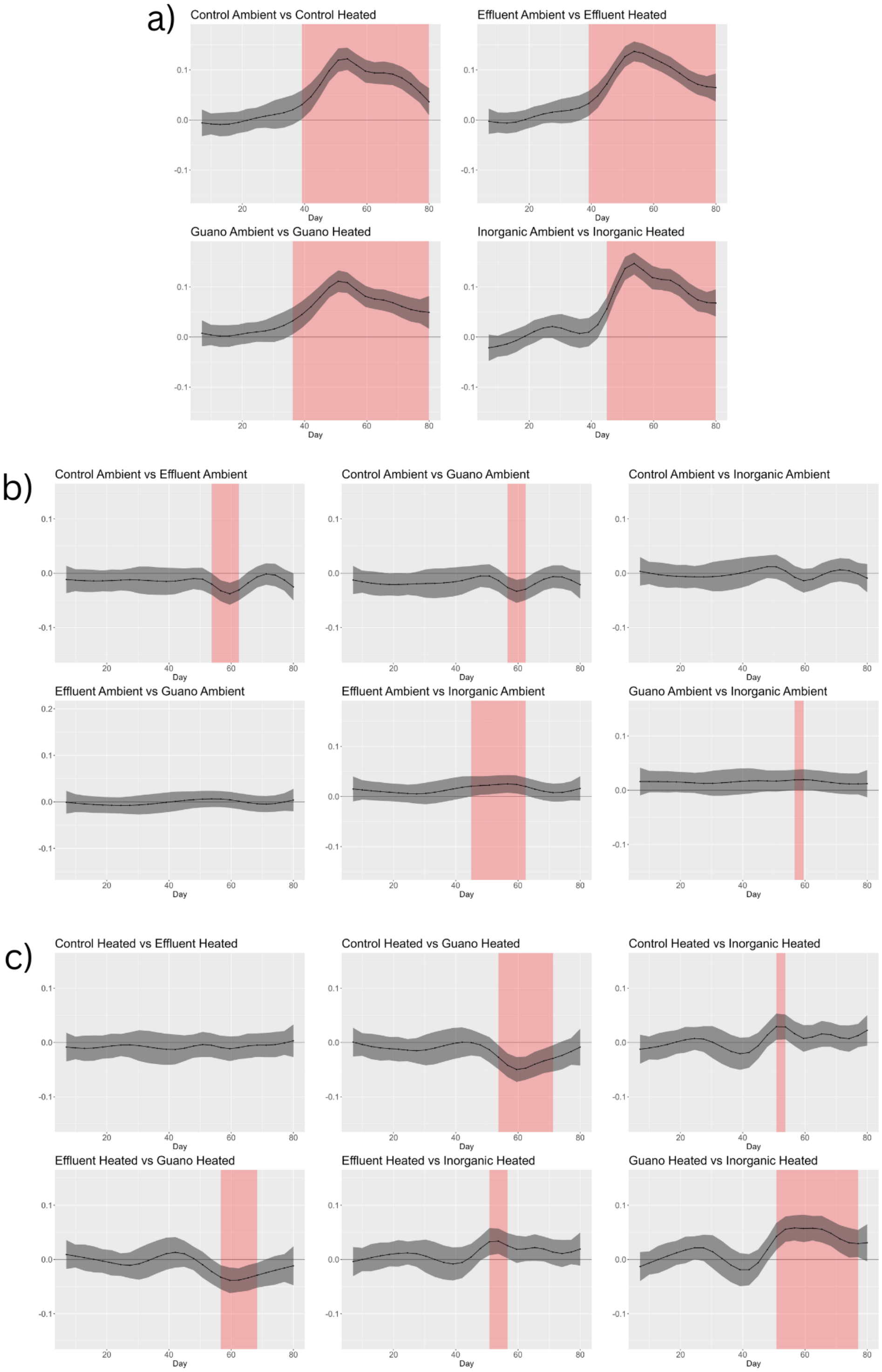


**Figure S7.** Model effects from *Porites compressa* GAMs with treatment differences between smoothers for Fv/Fm **(a)** temperature effects in the same nutrient treatment, **(b)** nutrient treatment effects in the ambient temperature, and **(c)** nutrient treatment effects in the heated temperature. Significant differences between treatment-level smoothers are indicated by red shading in the regions that do not include zero ± model confidence intervals.

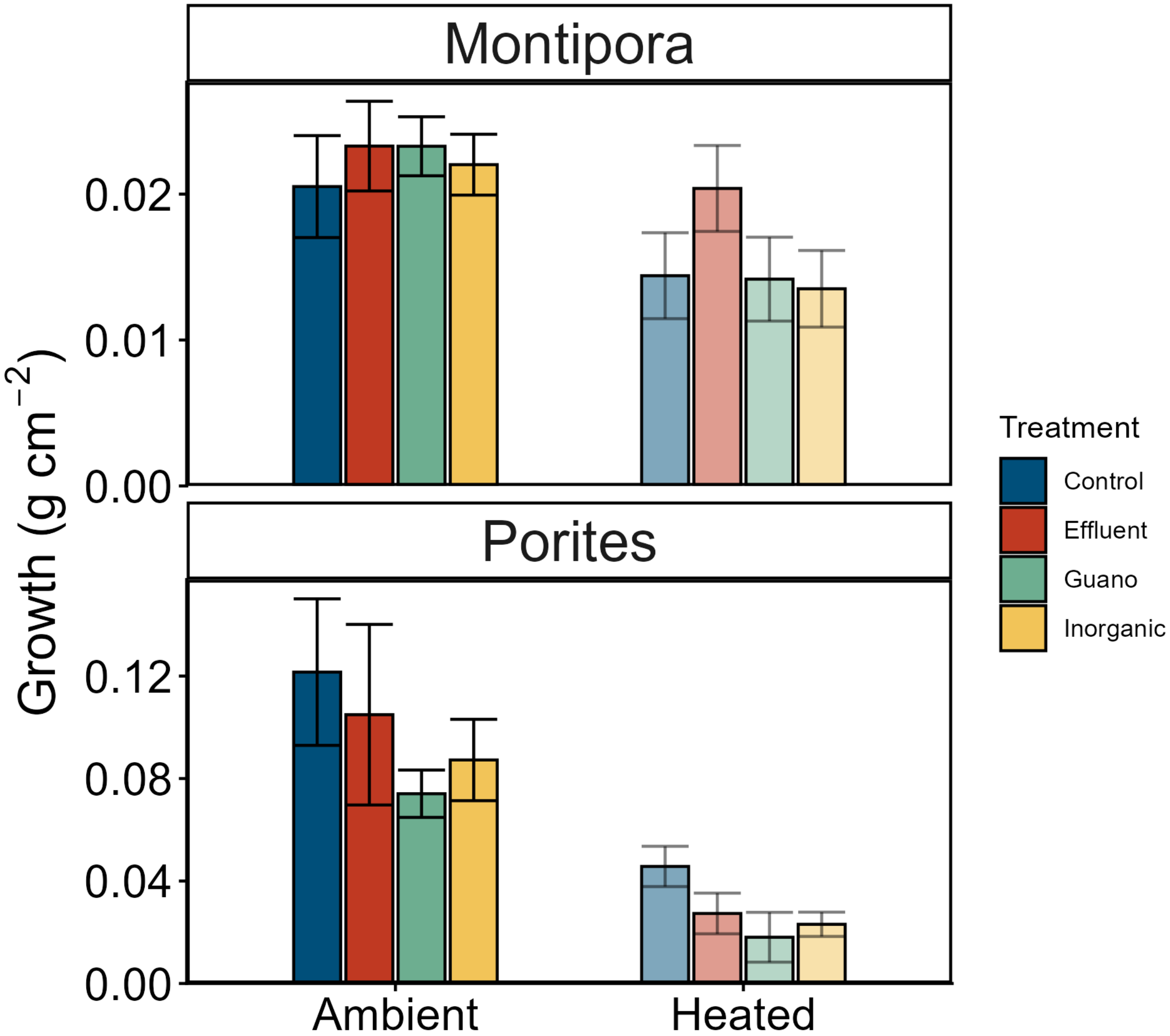


**Figure S8.** Coral growth (g $cm^{-2}$) measured as a change in buoyant weight from the beginning to the end of the experiment under different nutrient and temperature treatments. For both species, temperature significantly reduced coral growth, but no nutrient treatment effect was detected. Bars represent mean values (±SE).

**Table S1.** Mzmine feature finding settings

| **MzMine Steps** | | | |
|---|---|---|---|
| Raw Data import | | | |
| Mass Detection | Scans | MS level | 1 |
| | | Polarity | any |
| | | Spectrum | any |
| | Mass detector | Centroid | |
| | | Noise level | 5.0E5 |
| Mass Detection | Scans | MS level | 2 |
| | | Polarity | any |
| | | Spectrum | any |
| | Mass detector | Centroid | |
| | | Noise level | 5.0E3 |
| Chromatogram Builder | Scans | MS level | 1 |
| | | Polarity | any |
| | | Spectrum | any |
| | Min time span | | 0.01 |
| | Min height | | 8.0E5 |
| | m/z tolerance | m/z | 0.01 |
| | | ppm | 10 |
| Chromatogram deconvolution | Algorithm: Baseline cut-off | Minimum peak height | 8.0E5 |
| | | Peak duration range | 0.01-3.00 |
| | | Baseline level | 5.0E5 |
| | m/z center calculation | Median | |
| | m/z range for MS2 scan pairing | box checked | 0.02 |
| | RT range for MS2 scan pairing | box checked | 0.1 |
| | Remove original peak list | box checked | |
| Join aligned | m/z tolerance | m/z | 0.01 |
| | | ppm | 10 |
| | weight for m/z | 75 | |
| | Retention time tolerance | 0.15 | |
| | Weight for RT | 25 | |

**Table S1.** continued

| | | | |
|---|---|---|---|
| Peak list row filter | Minimum peaks in row | box checked | 2 |
| | Minimum peaks in an isotope pattern | box checked | 2 |
| | Keep or remove rows | Keep rows that match all criteria | |
| | Reset the peak number ID | box checked | |
| Peak list row filter | Keep only peaks with MS2 scan (GNPS) | box checked | |
| | Reset the peak number ID | box checked | |
| Peak finder | Intensity Tolerance | 10% | |
| | m/z | m/z | 0.01 |
| | | ppm | 10.0 |
| | Retention time tolerance | 0.15 | |

**Table S2.** SIRIUS settings

| Parameter Name | Parameter Value |
| --- | --- |
| IsotopeSettings.filter | true |
| Timeout.secondsPerTree | 150 |
| FormulaSettings.enforced | HCNOP |
| Timeout.secondsPerInstance | 500 |
| AdductSettings.detectable | [M+K]+,[M-H2O+H]+,[M-H4O2+H]+,[M+H3N+H]+,[M+H]+,[M+Na]+ |
| UseHeuristic.mzToUseHeuristicOnly | 750 |
| AlgorithmProfile | orbitrap |
| IsotopeMs2Settings | IGNORE |
| MS2MassDeviation.allowedMassDeviation | 10.0ppm |
| NumberOfCandidatesPerIon | 1 |
| UseHeuristic.mzToUseHeuristic | 300 |
| FormulaSettings.detectable | B,Cl,Br,Se,S |
| NumberOfCandidates | 100 |
| ZodiacNumberOfConsideredCandidatesAt300Mz | 10 |
| ZodiacRunInTwoSteps | true |
| ZodiacEdgeFilterThresholds.minLocalConnections | 3 |
| ZodiacEdgeFilterThresholds.thresholdFilter | 0.97 |
| ZodiacEpochs.burnInPeriod | 2000 |
| ZodiacEpochs.numberOfMarkovChains | 10 |
| ZodiacNumberOfConsideredCandidatesAt800Mz | 50 |
| ZodiacEpochs.iterations | 20000 |
| AdductSettings.fallback | [M+K]+,[M+H]+,[M+Na]+ |
| FormulaResultThreshold | true |
| InjectElGordoCompounds | true |
| StructureSearchDB | All |

**Table S3.** Fate of the twenty-four coral fragments from each of the nine colonies of each coral species (*Montipora capitata* and *Porites compressa*).

| Fragment Number | Nutrient Treatment | Temperature Treatment | Fate |
| --- | --- | --- | --- |
| 1 | Control | Ambient | Sampled after bleaching period |
| 2 | Effluent | Ambient | Sampled after bleaching period |
| 3 | Guano | Ambient | Sampled after bleaching period |
| 4 | Inorganic | Ambient | Sampled after bleaching period |
| 5 | Control | Heated | Sampled after bleaching period |
| 6 | Effluent | Heated | Sampled after bleaching period |
| 7 | Guano | Heated | Sampled after bleaching period |
| 8 | Inorganic | Heated | Sampled after bleaching period |
| 9 | Control | Ambient | Sampled after recovery period |
| 10 | Effluent | Ambient | Sampled after recovery period |
| 11 | Guano | Ambient | Sampled after recovery period |
| 12 | Inorganic | Ambient | Sampled after recovery period |
| 13 | Control | Heated | Sampled after recovery period |
| 14 | Effluent | Heated | Sampled after recovery period |
| 15 | Guano | Heated | Sampled after recovery period |
| 16 | Inorganic | Heated | Sampled after recovery period |
| 17 | Control | Ambient | Nondestructively sampled at multiple timepoints |
| 18 | Effluent | Ambient | Nondestructively sampled at multiple timepoints |
| 19 | Guano | Ambient | Nondestructively sampled at multiple timepoints |
| 20 | Inorganic | Ambient | Nondestructively sampled at multiple timepoints |
| 21 | Control | Heated | Nondestructively sampled at multiple timepoints |
| 22 | Effluent | Heated | Nondestructively sampled at multiple timepoints |
| 23 | Guano | Heated | Nondestructively sampled at multiple timepoints |
| 24 | Inorganic | Heated | Nondestructively sampled at multiple timepoints |

**Table S4.** Estimated concentrations of delivered inorganic nutrients in µmol/L. Delivered concentrations to treatment aquaria were estimated using the input rate of the measured dosing container concentrations multiplied by the input rate of the measured mesocosm seawater concentrations.

| *Species* | *Nutrient* | *Control* | *Effluent* | *Guano* | *Inorganic* |
|---|---:|---:|---:|---:|---:|
| Montipora | TN | 10.028 | 14.406 | 14.878 | 11.364 |
| | TP | 0.437 | 0.657 | 1.125 | 0.430 |
| | $PO_4$ | 0.274 | 0.4994 | 0.986 | 0.291 |
| | $SiO_4$ | 7.933 | 8.514 | 7.850 | 7.792 |
| | N + N | 1.179 | 1.733 | 1.230 | 1.203 |
| | $NH_4^+$ | 1.380 | 5.571 | 6.596 | 3.363 |
| Porites | TN | 9.549 | 14.388 | 14.864 | 11.919 |
| | TP | 0.392 | 0.694 | 1.356 | 0.441 |
| | $PO_4$ | 0.249 | 0.525 | 1.220 | 0.302 |
| | $SiO_4$ | 8.213 | 8.766 | 8.008 | 7.900 |
| | N + N | 1.204 | 1.756 | 1.218 | 1.150 |
| | $NH_4^+$ | 1.354 | 6.004 | 6.697 | 3.484 |

**Table S5.** Statistical analysis of nutrient concentrations in the concentrated dosing containers as a function of nutrient treatment. *SS* = sum of squares; *df* = degrees of freedom in numerator and denominator; *F*= f-statistic; bold *p* values represent significant treatment effects ($p < 0.05$).

| *Dependent variable* | *SS* | *df* | *F* | *p* |
|---|---:|---:|---:|---:|
| TN | 8519 | 3, 20 | 123.08 | **<0.001** |
| TP | 220.4 | 3, 18 | 46.182 | **<0.001** |
| $PO_4$ | 225.49 | 3, 18 | 55.527 | **<0.001** |
| $SiO_4$ | 190.57 | 3, 18 | 5.871 | **<0.01** |
| N+N | 103.62 | 3, 17.014 | 8.824 | **<0.001** |
| $NH_4^+$ | 8474.4 | 3, 20 | 41.828 | **<0.001** |
| DOC | 3483.6 | 3, 17.146 | 4.518 | **0.016** |
| DON | 46.686 | 3, 19 | 0.579 | 0.6357 |

**Table S6.** Summary table of nutrient concentrations in the concentrated dosing containers. *SE* = standard error; *df* = degrees of freedom; $t$ = t-value; bold $p$ values represent significant effects ($p < 0.05$).

| *Dependent variable* | *Treatment* | *Estimate* | *SE* | *df* | *t* | *p* |
|---|---|---|---|---|---|---|
| TN | Control (Intercept) | 13.725 | 1.961 | 20 | 6.999 | **<0.001** |
| | Effluent | 41.893 | 2.773 | 20 | 15.107 | **<0.001** |
| | Guano | 46.190 | 2.773 | 20 | 16.656 | **<0.001** |
| | Inorganic | 16.845 | 2.773 | 20 | 6.074 | **<0.001** |
| TP | Control (Intercept) | 0.625 | 0.647 | 6.656 | 0.966 | 0.368 |
| | Effluent | 2.38 | 0.728 | 18 | 3.268 | **<0.01** |
| | Guano | 7.515 | 0.728 | 18 | 10.32 | **<0.001** |
| | Inorganic | 0.193 | 0.728 | 18 | 0.265 | 0.794 |
| $PO_4$ | Control (Intercept) | 0.372 | 0.602 | 6.477 | 0.617 | 0.558 |
| | Effluent | 2.278 | 0.672 | 18 | 3.392 | **<0.01** |
| | Guano | 7.650 | 0.672 | 18 | 11.389 | **<0.001** |
| | Inorganic | 0.315 | 0.672 | 18 | 0.469 | 0.645 |
| $SiO_4$ | Control (Intercept) | 6.657 | 1.968 | 4.577 | 3.383 | **<0.05** |
| | Effluent | 5.157 | 1.899 | 18 | 2.715 | **<0.05** |
| | Guano | -1.310 | 1.899 | 18 | -0.690 | 0.499 |
| | Inorganic | -2.062 | 1.899 | 18 | -1.086 | 0.292 |
| N + N | Control (Intercept) | 1.233 | 1.157 | 4.655 | 1.066 | 0.339 |
| | Effluent | 5.032 | 1.142 | 16.981 | 4.405 | **<0.001** |
| | Guano | 0.300 | 1.142 | 16.981 | 0.263 | 0.796 |
| | Inorganic | 0.337 | 1.203 | 17.051 | 0.280 | 0.783 |
| $NH_4^+$ | Control (Intercept) | 1.275 | 3.355 | 20 | 0.380 | 0.708 |
| | Effluent | 40.188 | 4.745 | 20 | 8.470 | **<0.001** |
| | Guano | 47.997 | 4.745 | 20 | 10.116 | **<0.001** |
| | Inorganic | 18.698 | 4.745 | 20 | 3.941 | **<0.001** |
| DOC | Control (Intercept) | 95.872 | 7.371 | 14.723 | 13.006 | **<0.001** |
| | Effluent | 25.973 | 9.718 | 17.281 | 2.673 | **0.016** |
| | Guano | 33.633 | 9.718 | 17.281 | 3.461 | **<0.01** |
| | Inorganic | 14.663 | 9.718 | 17.281 | 1.509 | 0.150 |
| DON | Control (Intercept) | 11.217 | 2.116 | 19 | 5.301 | **<0.001** |
| | Effluent | -3.327 | 2.992 | 19 | -1.112 | 0.280 |
| | Guano | -2.107 | 2.992 | 19 | -0.704 | 0.490 |
| | Inorganic | -3.613 | 3.138 | 19 | -1.151 | 0.264 |

**Table S7.** ANOVA table of nutrient concentrations in the treatment aquaria at T1 = pre-heat and at T2 = max heat stress. *SS* = sum of squares; *df* = degrees of freedom in numerator and denominator; *F*= f-statistic; bold *p* values represent significant effects ($p < 0.05$).

| *Dependent variable* | *Timepoint* | *Fixed Effect* | *SS* | *df* | *F* | *p* |
|---|---|---|---:|---:|---:|---:|
| TN | 1 | Treatment | 7.316 | 3, 10 | 1.0972 | 0.3949 |
| TN | 1 | Temperature | 0.644 | 1,10 | 0.290 | 0.6022 |
| TN | 2 | Treatment | 9.151 | 3, 11 | 1.862 | 0.194 |
| TN | 2 | Temperature | 44.422 | 1, 11 | 27.120 | **<0.001** |
| TP | 1 | Treatment | 0.449 | 3, 10 | 11.844 | **0.001** |
| TP | 1 | Temperature | 0.00006 | 1, 10 | 0.005 | 0.948 |
| TP | 2 | Treatment | 1.949 | 3, 10 | 3.044 | 0.079 |
| TP | 2 | Temperature | 0.223 | 1, 10 | 1.046 | 0.331 |
| $PO_4$ | 1 | Treatment | 0.451 | 3, 10 | 10.208 | **0.002** |
| $PO_4$ | 1 | Temperature | 0.001 | 1, 10 | 0.072 | 0.794 |
| $PO_4$ | 2 | Treatment | 1.869 | 3, 10 | 2.770 | 0.0970 |
| $PO_4$ | 2 | Temperature | 0.167 | 1, 10 | 0.754 | 0.405 |
| $SiO_4$ | 1 | Treatment | 4.515 | 3, 10 | 4.0628 | **0.04** |
| $SiO_4$ | 1 | Temperature | 0.024 | 1, 10 | 0.0649 | 0.804 |
| $SiO_4$ | 2 | Treatment | 1.2717 | 3, 10 | 0.3534 | 0.788 |

| | | | | | | |
|---|---|---|---|---|---|---|
| $SiO_4$ | 2 | Temperature | 9.4249 | 1, 10 | 7.8565 | **0.02** |
| N+N | 1 | Treatment | 0.003 | 3, 10 | 0.077 | 0.971 |
| N+N | 1 | Temperature | 0.001 | 1, 10 | 0.080 | 0.783 |
| N+N | 2 | Treatment | 0.023 | 3, 9.005 | 1.174 | 0.373 |
| N+N | 2 | Temperature | 0.011 | 1, 9.006 | 1.746 | 0.219 |
| $NH_4^+$ | 1 | Treatment | 0.156 | 3, 10 | 1.757 | 0.219 |
| $NH_4^+$ | 1 | Temperature | 0.055 | 1, 10 | 1.867 | 0.202 |
| $NH_4^+$ | 2 | Treatment | 0.112 | 3,11 | 0.935 | 0.457 |
| $NH_4^+$ | 2 | Temperature | 0.016 | 1, 11 | 0.406 | 0.537 |
| DOC | 1 | Treatment | 54.184 | 3, 10 | 0.615 | 0.621 |
| DOC | 1 | Temperature | 85.701 | 1, 10 | 2.918 | 0.118 |
| DOC | 2 | Treatment | 434.54 | 3, 9.006 | 2.250 | 0.152 |
| DOC | 2 | Temperature | 954.05 | 1, 9.007 | 14.818 | **<0.01** |
| DON | 1 | Treatment | 7.168 | 3, 11 | 1.399 | 0.295 |
| DON | 1 | Temperature | 1.015 | 1, 11 | 0.594 | 0.457 |
| DON | 2 | Treatment | 8.346 | 3, 11 | 2.249 | 0.140 |
| DON | 2 | Temperature | 36.754 | 1, 11 | 29.705 | **<0.001** |

**Table S8.** Summary table of nutrient concentrations in treatment aquaria at T1 = pre-heat and at T2 = max heat stress. *SE* = standard error; *df* = degrees of freedom; *t* = t-value; bold *p* values are significant effects ($p < 0.05$).

| *Dependent variable* | *Timepoint* | *Treatment* | *Estimate* | *SE* | *df* | *t* | *p* |
|---|---|---|---|---|---|---|---|
| TN | 1 | Control (Intercept) | 9.019 | 0.852 | 9.792 | 9.410 | **<0.001** |
| | | Effluent | 0.9525 | 1.054 | 10 | 0.904 | 0.387 |
| | | Guano | 1.830 | 1.054 | 10 | 1.736 | 0.113 |
| | | Inorganic | 0.475 | 1.054 | 10 | 0.451 | 0.662 |
| | | Heat | 0.401 | 0.745 | 10 | 0.538 | 0.602 |
| | 2 | Control (Intercept) | 7.709 | 0.716 | 11 | 10.775 | **<0.001** |
| | | Effluent | 0.550 | 0.905 | 11 | 0.608 | 0.556 |
| | | Guano | 2.065 | 0.905 | 11 | 2.282 | **0.043** |
| | | Inorganic | 0.850 | 0.905 | 11 | 0.939 | 0.368 |
| | | Heat | 3.333 | 0.640 | 11 | 5.208 | **<0.001** |
| TP | 1 | Control (Intercept) | 0.158 | 0.074 | 4.709 | 2.137 | 0.089 |
| | | Effluent | 0.028 | 0.079 | 1 | 0.346 | 0.736 |
| | | Guano | 0.395 | 0.079 | 1 | 4.971 | **<0.001** |
| | | Inorganic | 5.509e-17 | 0.079 | 1 | 0 | 1.00 |
| | | Heat | 0.004 | 0.056 | 1 | 0.067 | 0.948 |
| | 2 | Control (Intercept) | 0.067 | 0.278 | 6.987 | 0.241 | 0.817 |
| | | Effluent | -0.005 | 0.327 | 10 | -0.015 | 0.988 |
| | | Guano | 0.798 | 0.327 | 10 | 2.441 | **0.035** |
| | | Inorganic | -0.020 | 0.327 | 10 | -0.061 | 0.952 |
| | | Heat | 0.236 | 0.231 | 10 | 1.023 | 0.331 |
| $PO_4$ | 1 | Control (Intercept) | 0.058 | 0.083 | 4.046 | 0.699 | 0.523 |
| | | Effluent | -0.003 | 0.086 | 10 | -0.029 | 0.977 |
| | | Guano | 0.383 | 0.086 | 10 | 4.458 | **0.001** |
| | | Inorganic | -0.013 | 0.086 | 10 | -0.0146 | 0.887 |
| | | Heat | -0.016 | 0.061 | 10 | -0.268 | 0.794 |
| | 2 | Control (Intercept) | -0.066 | 0.289 | 6.619 | -0.227 | 0.827 |
| | | Effluent | 0.008 | 0.335 | 10 | 0.022 | 0.983 |
| | | Guano | 0.790 | 0.335 | 10 | 2.355 | **0.040** |
| | | Inorganic | -0.006 | 0.335 | 10 | -0.016 | 0.987 |
| | | Heat | 0.206 | 0.237 | 10 | 0.869 | 0.406 |
| $SiO_4$ | 1 | Control (Intercept) | 2.0838 | 0.3450 | 9.109 | 6.040 | **<0.001** |
| | | Effluent | -1.2425 | 0.4304 | 10 | -2.887 | **0.016** |
| | | Guano | -1.2675 | 0.4304 | 10 | -2.945 | **0.015** |
| | | Inorganic | -1.1600 | 0.4304 | 10 | -2.695 | **0.022** |
| | | Heat | 0.0775 | 0.3043 | 10 | 0.255 | 0.804 |
| | 2 | Control (Intercept) | 0.8325 | 1.1909 | 1.597 | 0.699 | 0.572 |
| | | Effluent | -0.2650 | 0.7745 | 10 | -0.342 | 0.739 |
| | | Guano | -0.5975 | 0.7745 | 10 | -0.771 | 0.458 |
| | | Inorganic | 0.1425 | 0.7745 | 10 | 0.184 | 0.858 |
| | | Heat | 1.5350 | 0.5476 | 10 | 2.803 | **0.019** |
| N+N | 1 | Control (Intercept) | 0.476 | 0.074 | 3.856 | 6.470 | **<0.01** |
| | | Effluent | 0.010 | 0.075 | 10 | 0.133 | 0.897 |
| | | Guano | 0.033 | 0.075 | 10 | 0.433 | 0.674 |
| | | Inorganic | 0.003 | 0.075 | 10 | 0.033 | 0.974 |
| | | Heat | 0.015 | 0.053 | 10 | 0.282 | 0.783 |
| | 2 | Control (Intercept) | 0.297 | 0.115 | 1.297 | 2.589 | 0.186 |
| | | Effluent | 0.087 | 0.062 | 9.011 | 1.388 | 0.198 |
| | | Guano | 0.100 | 0.057 | 9 | 1.757 | 0.113 |
| | | Inorganic | 0.060 | 0.057 | 9 | 1.054 | 0.319 |

| | | | | | | | |
|---|---|---|---|---|---|---|---|
| | | Heat | 0.056 | 0.042 | 9.006 | 1.321 | 0.219 |
| $NH_4^+$ | 1 | Control (Intercept) | 0.604 | 0.146 | 2.29 | 4.147 | **0.042** |
| | | Effluent | 0.235 | 0.122 | 10 | 1.933 | 0.082 |
| | | Guano | 0.033 | 0.122 | 10 | 0.267 | 0.795 |
| | | Inorganic | 0.183 | 0.122 | 10 | 1.501 | 0.164 |
| | | Heat | -0.118 | 0.086 | 10 | -1.367 | 0.202 |
| | 2 | Control (Intercept) | 0.526 | 0.112 | 11 | 4.697 | **<0.001** |
| | | Effluent | 0.155 | 0.142 | 11 | 1.095 | 0.297 |
| | | Guano | 0.225 | 0.142 | 11 | 1.590 | 0.140 |
| | | Inorganic | 0.173 | 0.142 | 11 | 1.219 | 0.245 |
| | | Heat | 0.064 | 0.100 | 11 | 0.637 | 0.537 |
| DOC | 1 | Control (Intercept) | 115.642 | 5.245 | 1.837 | 22.048 | **<0.01** |
| | | Effluent | 3.393 | 3.832 | 10 | 0.885 | 0.397 |
| | | Guano | 4.808 | 3.832 | 10 | 1.254 | 0.238 |
| | | Inorganic | 1.398 | 3.832 | 10 | 0.365 | 0.723 |
| | | Heat | -4.629 | 2.710 | 10 | -1.708 | 0.118 |
| | 2 | Control (Intercept) | 114.785 | 10.277 | 1.387 | 11.169 | **0.025** |
| | | Effluent | 10.638 | 5.674 | 9 | 1.875 | 0.094 |
| | | Guano | 10.593 | 5.674 | 9 | 1.867 | 0.095 |
| | | Inorganic | -0.541 | 6.213 | 9.014 | -0.087 | 0.933 |
| | | Heat | 16.194 | 4.207 | 9.007 | 3.849 | **<0.01** |
| DON | 1 | Control (Intercept) | 6.938 | 0.731 | 11 | 9.495 | **<0.001** |
| | | Effluent | 0.708 | 0.924 | 11 | 0.765 | 0.460 |
| | | Guano | 1.765 | 0.924 | 11 | 1.910 | 0.083 |
| | | Inorganic | 0.290 | 0.924 | 11 | 0.314 | 0.760 |
| | | Heat | 0.504 | 0.654 | 11 | 0.771 | 0.4571 |
| | 2 | Control (Intercept) | 6.977 | 0.622 | 11 | 11.220 | **<0.001** |
| | | Effluent | -0.055 | 0.787 | 11 | -0.070 | 0.946 |
| | | Guano | 1.740 | 0.787 | 11 | 2.212 | **0.049** |
| | | Inorganic | 0.618 | 0.787 | 11 | 0.785 | 0.449 |
| | | Heat | 3.031 | 0.556 | 11 | 5.450 | **<0.001** |

**Table S9.** Chi squared table of the elemental composition and the oxidation potential energy yield of the dissolved organic matter within each treatment in the concentrated dosing containers. *Chisq*= chi-square value; *df* = degrees of freedom in numerator and denominator; bold *p* values represent significant effects ($p < 0.05$).

| *Dependent variable* | *Chisq* | *df* | *p* |
| --- | ---: | ---: | ---: |
| H:C | 2381.667 | 3 | **< 0.001** |
| O:C | 204.436 | 3 | **< 0.001** |
| N:C | 901.310 | 3 | **< 0.001** |
| P:C | 85.474 | 3 | **< 0.001** |
| weightNOSC | 577.259 | 3 | **< 0.001** |
| weightGcox | 577.064 | 3 | **< 0.001** |

**Table S10.** ANOVA table of the total ion count (TIC) of the dissolved organic matter within each treatment in the concentrated dosing containers. *SS* = sum of squares; *df* = degrees of freedom in numerator and denominator; *F*= f-statistic; bold *p* values represent significant effects ($p < 0.05$).

| *Dependent variable* | *SS* | *df* | *F* | *p* |
| --- | ---: | ---: | ---: | ---: |
| TIC | 1.4057 | 3 | 56.8647 | **<0.001** |

**Table S11.** Model section for candidate GAM models, bold indicates selected models with lowest AIC scores. Delta AIC is the difference between the selected model and the global smoother model. The model was run across eight treatments of nutrient treatment x temperature. The *s(Day)* GAM fits a global smoother to all data. The *Treatment + s(Day)* GAM has a global smoother and allows for off-set intercepts according to treatments. The *Treatment + s(Day, by=Treatment)* GAM has parametric terms (*Treatment*) and separate smoothers for each treatment allowing for different slopes.

| *Species* | *Model* | *df* | *AIC* | *Delta AIC* |
|---|---|---:|---:|---:|
| *Montipora* | ~s(Day) | 7.3 | -1576.2 | |
| | ~Treatment + s(Day) | 14.9 | -1643.7 | |
| | **~ Treatment + s(Day, by=Treatment)** | **29.8** | **-1710.0** | **-133.8** |
| *Porites* | ~s(Day) | 8.7 | -2313.2 | |
| | ~Treatment + s(Day) | 16.2 | -2609.8 | |
| | **~ Treatment + s(Day, by=Treatment)** | **59.9** | **-2924.6** | **-611.4** |

**Table S12.** Generalized additive models (GAM) testing factor-smooth interaction effects (nutrient x treatment) on photochemical efficiency ($F_v/F_m$) across the 80 day experiment. ANOVA tables were generated by *anova.gam()*.

| *Species* | *Effect* | *edf* | *Ref df* | *F* | *p* |
| --- | --- | ---: | ---: | ---: | ---: |
| *Montipora* | Control Ambient | 1 | 1 | 0.177 | 0.674 |
| | Effluent Ambient | 1 | 1 | 0.348 | 0.555 |
| | Guano Ambient | 1 | 1 | 0.481 | 0.488 |
| | Inorganic Ambient | 1 | 1 | 0.018 | 0.894 |
| | Control Heated | 5.310 | 6.424 | 4.608 | **<0.001** |
| | Effluent Heated | 3.240 | 3.994 | 14.188 | **<0.001** |
| | Guano Heated | 5.100 | 6.190 | 4.232 | **<0.001** |
| | Inorganic Heated | 3.111 | 3.851 | 9.282 | **<0.001** |
| *Porites* | Control Ambient | 7.503 | 8.449 | 3.808 | **<0.01** |
| | Effluent Ambient | 3.6 | 4.435 | 3.306 | **<0.01** |
| | Guano Ambient | 4.774 | 5.82 | 4.424 | **<0.01** |
| | Inorganic Ambient | 5.413 | 6.536 | 4.685 | **<0.001** |
| | Control Heated | 6.640 | 7.766 | 49.364 | **<0.001** |
| | Effluent Heated | 7.343 | 8.342 | 46.305 | **<0.001** |
| | Guano Heated | 7.324 | 8.33 | 32.701 | **<0.001** |
| | Inorganic Heated | 8.314 | 8.873 | 55.318 | **<0.001** |

**Table S13.** Statistical analysis from ANOVA’s run on linear mixed effects models of bleached and non-bleached *Montipora capitata* physiology under 4 nutrient treatments during bleaching and recovery. *SS* = sum of squares; *df* = degrees of freedom in numerator and denominator; bold *p* values represent significant effects ($p < 0.05$).

| *Dependent variable* | *Effect* | *SS* | *df* | *F* | *p* |
| --- | --- | --- | --- | --- | --- |
| *Bleaching* | | | | | |
| $\log_{10}$ Symbiont density (cells $gdw^{-1}$) | Treatment | 0.0706 | 3, 28 | 0.7111 | 0.5536 |
| | Temperature | 1.1812 | 1, 28 | 35.6916 | **<0.001** |
| | Treatment x Temperature | 0.0374 | 3, 28 | 0.3765 | 0.7706 |
| $\log_{10}$Chlorophyll ($a + c_2$) (μg $gdw^{-1}$) | Treatment | 0.2580 | 3, 55 | 4.9357 | **<0.01** |
| | Temperature | 0.1595 | 1, 55 | 9.1517 | **<0.001** |
| | Treatment x Temperature | 0.1756 | 3, 55 | 3.3590 | **0.0251** |
| *Recovery* | | | | | |
| $\log_{10}$Symbiont density (cells $gdw^{-1}$) | Treatment | 0.0272 | 3, 27 | 0.2065 | 0.8910 |
| | Temperature | 0.5796 | 1, 27 | 13.2222 | **<0.01** |
| | Treatment x Temperature | 0.1877 | 3, 27 | 1.4272 | 0.2566 |
| $\log_{10}$Chlorophyll ($a + c_2$) (μg $gdw^{-1}$) | Treatment | 0.2714 | 3, 52 | 1.6161 | 0.1969 |
| | Temperature | 0.4253 | 1, 52 | 7.5961 | **<0.01** |
| | Treatment x Temperature | 0.1496 | 3, 52 | 0.8905 | 0.4523 |
| Growth (g $cm^{-2}$) | Treatment | 0.0006 | 3, 120 | 2.5748 | 0.0571 |
| | Temperature | 0.0020 | 1, 120 | 27.1484 | **<0.001** |
| | Treatment x Temperature | 0.0003 | 3, 120 | 1.5035 | 0.2172 |

**Table S14.** Statistical analysis from ANOVA’s run on linear mixed effects models of bleached and non-bleached *Porites compressa* physiology under 4 nutrient treatments during bleaching and recovery. *SS* = sum of squares; *df* = degrees of freedom in numerator and denominator; bold *p* values represent significant effects ($p < 0.05$).

| *Dependent variable* | *Effect* | *SS* | *df* | *F* | *p* |
| --- | --- | --- | --- | --- | --- |
| *Bleaching* | | | | | |
| $\log_{10}$Symbiont density (cells $gdw^{-1}$) | Treatment | 0.1487 | 3, 26 | 2.0410 | 0.1323 |
| | Temperature | 3.9388 | 1, 27 | 162.2289 | **<0.001** |
| | Treatment x Temperature | 0.1595 | 3, 26 | 2.1904 | 0.1128 |
| $\log_{10}$Chlorophyll ($a + c_2$) (µg $gdw^{-1}$) | Treatment | 0.5068 | 3, 63 | 1.3742 | 0.2588 |
| | Temperature | 6.7879 | 1, 63 | 55.2194 | **<0.001** |
| | Treatment x Temperature | 0.2949 | 3, 63 | 0.7997 | 0.4987 |
| *Recovery* | | | | | |
| $\log_{10}$Symbiont density (cells $gdw^{-1}$) | Treatment | 0.1107 | 3, 22 | 1.0464 | 0.3919 |
| | Temperature | 2.2975 | 1, 22 | 65.1845 | **<0.001** |
| | Treatment x Temperature | 0.1668 | 3, 22 | 1.5777 | 0.2235 |
| $\log_{10}$Chlorophyll ($a + c_2$) (µg $gdw^{-1}$) | Treatment | 0.2781 | 3, 47 | 1.9169 | 0.1397 |
| | Temperature | 1.8277 | 1, 48 | 37.7925 | **<0.001** |
| | Treatment x Temperature | 0.7974 | 3, 47 | 5.4960 | **<0.01** |
| Growth (g $cm^{-2}$) | Treatment | 0.0229 | 3, 106 | 1.3034 | 0.2772 |
| | Temperature | 0.1421 | 1, 108 | 24.2944 | **<0.001** |
| | Treatment x Temperature | 0.0028 | 3, 106 | 0.1600 | 0.9230 |

**Table S15.** Summary table of bleached and non-bleached *Montipora capitata* physiology under 4 nutrient treatments during bleaching and recovery. *SE* = standard error; *df* = degrees of freedom; *t* = t-value; bold *p* values are significant effects ($p < 0.05$).

| *Dependent variable* | *Fixed Effect* | *Estimate* | *SE* | *df* | *t* | *p* |
|---|---|---|---|---|---|---|
| *Bleaching* | | | | | | |
| $\log_{10}$Symbiont density (cells $gdw^{-1}$) | Control (Intercept) | 8.142 | 0.138 | 8 | 59.188 | **<0.001** |
| | Effluent | -0.055 | 0.115 | 28 | -0.476 | 0.638 |
| | Guano | -0.006 | 0.115 | 28 | -0.055 | 0.956 |
| | Inorganic | -0.073 | 0.115 | 28 | -0.631 | 0.533 |
| | Heat | -0.420 | 0.115 | 28 | -3.653 | **0.001** |
| | Effluent:Heat | 0.043 | 0.163 | 28 | 0.261 | 0.796 |
| | Guano:Heat | 0.162 | 0.163 | 28 | 0.995 | 0.328 |
| | Inorganic:Heat | 0.102 | 0.163 | 28 | 0.627 | 0.536 |
| $\log_{10}$Chlorophyll ($a + c_2$) (μg $gdw^{-1}$) | Control (Intercept) | 2.738 | 0.065 | 21 | 41.839 | **<0.001** |
| | Effluent | 0.025 | 0.062 | 55 | 0.395 | 0.695 |
| | Guano | 0.165 | 0.062 | 55 | 2.653 | **0.010** |
| | Inorganic | -0.068 | 0.064 | 55 | -1.061 | 0.293 |
| | Heat | -0.168 | 0.062 | 55 | -2.701 | **0.009** |
| | Effluent:Heat | 0.050 | 0.088 | 55 | 0.570 | 0.571 |
| | Guano:Heat | -0.002 | 0.088 | 55 | -0.027 | 0.979 |
| | Inorganic:Heat | 0.245 | 0.090 | 55 | 2.732 | **0.008** |
| *Recovery* | | | | | | |
| $\log_{10}$Symbiont density (cells $gdw^{-1}$) | Control (Intercept) | 8.279 | 0.145 | 9 | 57.250 | **<0.001** |
| | Effluent | -0.126 | 0.132 | 27 | -0.951 | 0.350 |
| | Guano | -0.001 | 0.132 | 27 | -0.011 | 0.992 |
| | Inorganic | -0.104 | 0.127 | 27 | -0.815 | 0.422 |
| | Heat | -0.440 | 0.132 | 27 | -3.326 | **0.003** |
| | Effluent:Heat | 0.305 | 0.187 | 27 | 1.627 | 0.115 |
| | Guano:Heat | 0.119 | 0.194 | 27 | 0.615 | 0.543 |
| | Inorganic:Heat | 0.341 | 0.191 | 27 | 1.781 | 0.086 |
| $\log_{10}$Chlorophyll ($a + c_2$) (μg $gdw^{-1}$) | Control (Intercept) | 2.620 | 0.100 | 31 | 26.307 | **<0.001** |
| | Effluent | -0.054 | 0.112 | 52 | -0.487 | 0.628 |
| | Guano | 0.131 | 0.112 | 52 | 1.174 | 0.246 |
| | Inorganic | 0.052 | 0.112 | 52 | 0.451 | 0.654 |
| | Heat | -0.117 | 0.112 | 52 | -1.013 | 0.316 |
| | Effluent:Heat | 0.051 | 0.161 | 52 | 0.315 | 0.754 |
| | Guano:Heat | -0.023 | 0.166 | 52 | -0.136 | 0.893 |
| | Inorganic:Heat | -0.198 | 0.163 | 52 | -1.214 | 0.230 |
| Growth (g $cm^{-2}$) | Control (Intercept) | 0.021 | 0.003 | 16 | 6.069 | **<0.001** |
| | Effluent | 0.003 | 0.003 | 120 | 0.974 | 0.332 |
| | Guano | 0.003 | 0.003 | 120 | 0.970 | 0.334 |
| | Inorganic | 0.002 | 0.003 | 120 | 0.527 | 0.599 |
| | Heat | -0.007 | 0.003 | 120 | -2.500 | **0.014** |
| | Effluent:Heat | 0.004 | 0.004 | 120 | 1.091 | 0.278 |
| | Guano:Heat | -0.004 | 0.004 | 120 | -0.911 | 0.364 |
| | Inorganic:Heat | -0.002 | 0.004 | 120 | -0.497 | 0.620 |

**Table S16.** Summary table of bleached and non-bleached *Porites compressa* physiology under 4 nutrient treatments during bleaching and recovery. *SE* = standard error; *df* = degrees of freedom; *t* = t-value; bold *p* values are significant effects ($p < 0.05$).

| *Dependent variable* | *Fixed Effect* | *Estimate* | *SE* | *df* | *t* | *p* |
|---|---|---|---|---|---|---|
| *Bleaching* | | | | | | |
| $\log_{10}$Symbiont density (cells $gdw^{-1}$) | Control (Intercept) | 8.276 | 0.072 | 29 | 114.554 | **<0.001** |
| | Effluent | 0.004 | 0.099 | 26 | 0.041 | 0.967 |
| | Guano | -0.072 | 0.099 | 26 | -0.734 | 0.469 |
| | Inorganic | -0.111 | 0.099 | 26 | -1.128 | 0.269 |
| | Heat | -0.619 | 0.099 | 26 | -6.285 | **<0.001** |
| | Effluent:Heat | -0.232 | 0.139 | 26 | -1.665 | 0.108 |
| | Guano:Heat | 0.145 | 0.151 | 27 | 0.960 | 0.346 |
| | Inorganic:Heat | -0.053 | 0.139 | 26 | -0.382 | 0.706 |
| $\log_{10}$Chlorophyll ($a + c_2$) (μg $gdw^{-1}$) | Control (Intercept) | 2.615 | 0.117 | 63 | 22.378 | **<0.001** |
| | Effluent | 0.292 | 0.165 | 63 | 1.768 | 0.082 |
| | Guano | 0.102 | 0.165 | 63 | 0.618 | 0.539 |
| | Inorganic | 0.187 | 0.165 | 63 | 1.133 | 0.262 |
| | Heat | -0.590 | 0.165 | 63 | -3.569 | **<0.001** |
| | Effluent:Heat | -0.143 | 0.237 | 63 | -0.600 | 0.551 |
| | Guano:Heat | 0.170 | 0.234 | 63 | 0.726 | 0.470 |
| | Inorganic:Heat | -0.143 | 0.234 | 63 | -0.613 | 0.542 |
| *Recovery* | | | | | | |
| $\log_{10}$Symbiont density (cells $gdw^{-1}$) | Control (Intercept) | 8.319 | 0.091 | 22 | 91.511 | **<0.001** |
| | Effluent | 0.078 | 0.119 | 21 | 0.655 | 0.520 |
| | Guano | 0.038 | 0.119 | 21 | 0.324 | 0.749 |
| | Inorganic | 0.059 | 0.119 | 21 | 0.499 | 0.623 |
| | Heat | -0.366 | 0.139 | 22 | -2.640 | **0.015** |
| | Effluent:Heat | -0.158 | 0.196 | 22 | -0.808 | 0.428 |
| | Guano:Heat | -0.244 | 0.212 | 22 | -1.153 | 0.261 |
| | Inorganic:Heat | -0.389 | 0.182 | 21 | -2.128 | **0.045** |
| $\log_{10}$Chlorophyll ($a + c_2$) (μg $gdw^{-1}$) | Control (Intercept) | 2.904 | 0.080 | 47 | 36.304 | **<0.001** |
| | Effluent | 0.246 | 0.104 | 46 | 2.369 | **0.022** |
| | Guano | 0.323 | 0.104 | 46 | 3.112 | **0.003** |
| | Inorganic | 0.300 | 0.107 | 46 | 2.802 | **0.007** |
| | Heat | -0.060 | 0.111 | 47 | -0.536 | 0.595 |
| | Effluent:Heat | -0.214 | 0.157 | 47 | -1.361 | 0.180 |
| | Guano:Heat | -0.380 | 0.174 | 47 | -2.190 | **0.034** |
| | Inorganic:Heat | -0.608 | 0.154 | 47 | -3.936 | **<0.001** |
| Growth (g $cm^{-2}$) | Control (Intercept) | 0.122 | 0.020 | 63 | 5.985 | **<0.001** |
| | Effluent | -0.017 | 0.026 | 105 | -0.653 | 0.515 |
| | Guano | -0.048 | 0.026 | 105 | -1.867 | 0.065 |
| | Inorganic | -0.035 | 0.026 | 105 | -1.359 | 0.177 |
| | Heat | -0.080 | 0.027 | 106 | -2.997 | **0.003** |
| | Effluent:Heat | -0.004 | 0.041 | 106 | -0.091 | 0.928 |
| | Guano:Heat | 0.020 | 0.041 | 107 | 0.477 | 0.634 |
| | Inorganic:Heat | 0.017 | 0.037 | 106 | 0.453 | 0.652 |
